# The Effect of Molecular Structure and Environmental Conditions on PFAS Biotransformation: A Literature-Derived Machine Learning Analysis

**DOI:** 10.64898/2026.12.23.776286

**Authors:** Hyun Yoon, John Han, Lisa Alvarez-Cohen, David L. Sedlak

## Abstract

Although researchers have reported results from laboratory studies indicating that molecular structure and environmental conditions (e.g., microbial community, soil type) affect per- and polyfluoroalkyl substances (PFAS) biotransformation rates, differences among experimental protocols make it difficult to use this information to predict the likelihood that compounds will be transformed under different conditions. To address this limitation, a database consisting of 449 experimental observations for 150 PFAS was evaluated using various machine learning tools. The Extreme Gradient Boosting (XGBoost) classifier model achieved the highest mean balanced accuracy (0.821 ± 0.065) and specificity (0.731 ± 0.154) under stratified nested cross-validation. SHapley Additive exPlanations (SHAP) identified reactive carbon count, molecular charge, PFAS subclass, redox condition, and solid-to-liquid ratio as influential contributors to model predictions. Solid-to-liquid ratio showed charge-dependent associations with model predictions; higher solid loading was associated with lower biotransformation potential, particularly for zwitterionic and cationic PFAS. Subclass-condition coverage analysis revealed mixed outcomes for fluorotelomer sulfonates and substantial gaps under anaerobic conditions and high solid contents, generating testable hypotheses for laboratory and field validation. Our framework provides a means of evaluating large numbers of laboratory studies to predict the likelihood of contaminant transformation under different conditions.

**TOC graphic:** 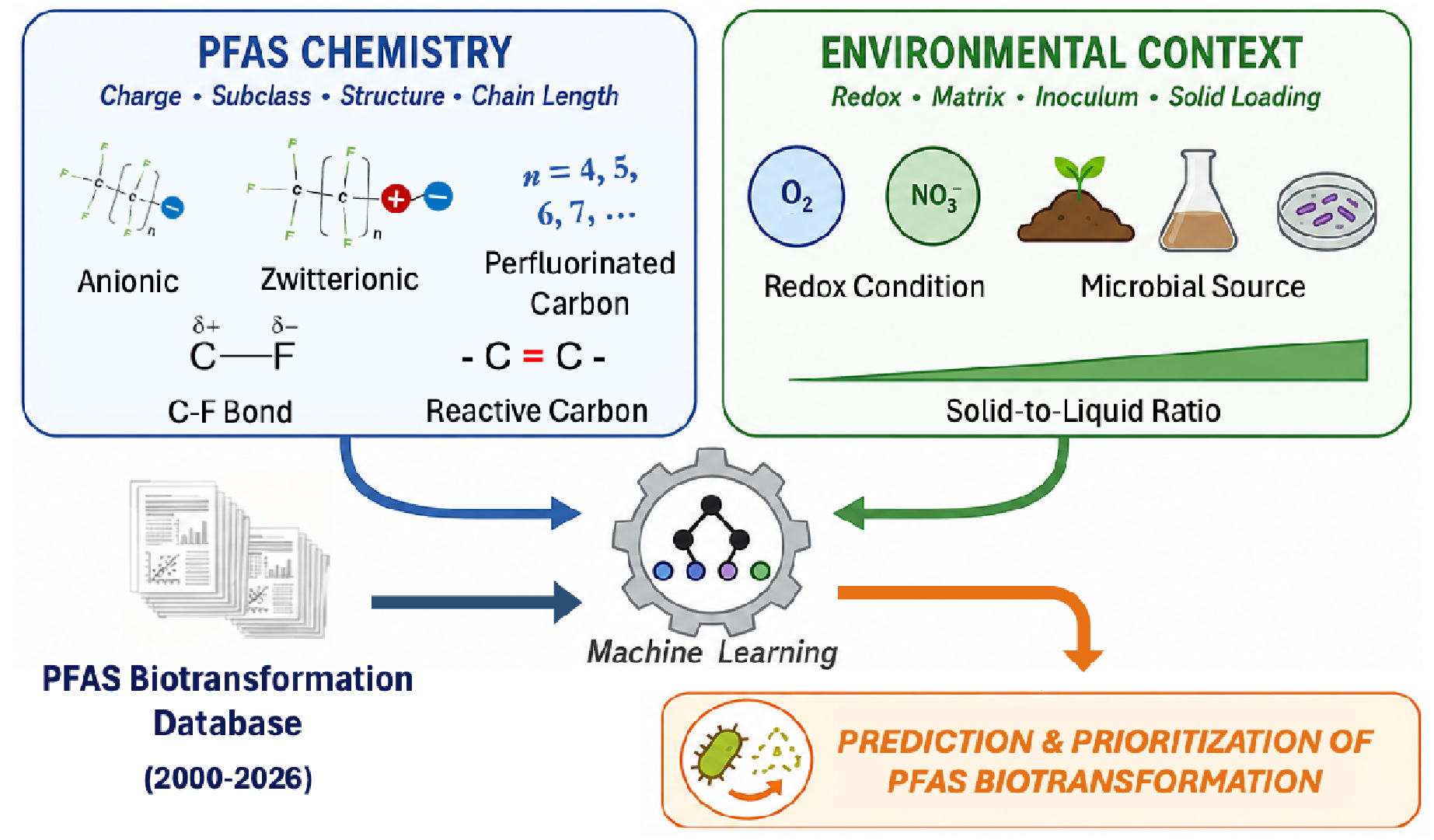

**Synopsis:** A machine learning model predicts the likelihood of PFAS biotransformation from published data collected under disparate conditions.

## Introduction

Per- and polyfluoroalkyl substances (PFAS) are persistent global contaminants with diverse structures,^1–8^ including compounds that can be biotransformed into shorter-chain intermediates or terminal perfluoroalkyl acids.^9–11^ Predicting the likelihood of biotransformation of these labile compounds (i.e., precursors) under different conditions is crucial to assessing PFAS transport, exposure, and the performance of remedial technologies.^7, 12, 13^ Although many researchers have reported results from laboratory studies on the biotransformation of PFAS precursors, the experimental designs have employed vastly different experimental conditions with respect to terminal electron acceptors, microbial community source, solids type (e.g., aquifer solids, soil), solid-to-liquid ratio, and PFAS spiking method.^7, 14^ For instance, the biotransformation of 6:2 fluorotelomer sulfonate (6:2 FTS) has been observed only under aerobic conditions,^15–17^ whereas studies of 6:2 fluorotelomer sulfonamide alkylbetaine (6:2 FTAB) have examined its occurrence in surface waters and its fate in aerobic sludge and soil slurries.^18–20^

Differences in experimental conditions and variability in biotransformation rates due to subtle differences in PFAS structure complicate efforts to predict PFAS biotransformation rates for PFAS subclasses under different environmental conditions.^7, 14^ A recent meta-analysis identified associations between reported PFAS biotransformation and redox conditions, culture type, and molecular structure.^21^ Cheminformatics resources, such as enviPath and the enviPath-PFAS database, provide structured repositories for pathway annotation, rule-based biotransformation networks, and experimental metadata.^22–24^ Although these network-centric frameworks provide insight into biotransformation pathways, their limited capacity to model environmental phenomena such as soil-water partitioning restricts their application in efforts to make robust predictions under different environmental conditions.

Data science approaches, including machine learning, have been employed recently to predict PFAS occurrence, exposure, physicochemical properties, and sorption behavior.^25–30^ Most of these studies have relied primarily on molecular descriptors, with relatively limited effort to incorporate experimental conditions as predictive variables.^25, 29^ This is particularly problematic for predicting biotransformation rates because microbial community structure and bioavailability can have large impacts on contaminant transformation potential. The few efforts to include environmental descriptors in machine learning predictions have shown considerable promise. For example, Joseph *et al.*^28^ reported that co-occurring contaminants (e.g., pesticides, pharmaceuticals, manufacturing intermediates) enhanced machine-learning predictions of contaminant sources, while other researchers demonstrated that soil chemistry and matrix properties improve predictions of PFAS transport and sorption.^26, 27^ Fewer attempts have been made to employ environmental and PFAS-specific descriptors to predict PFAS biotransformation because relatively few studies of PFAS precursor biotransformation were available until recently.

To address this limitation, we employ machine learning tools to assess the effects of including environmental variables and PFAS structural information in efforts to predict PFAS precursor biotransformation outcomes from previously published studies. The impacts of environmental conditions and PFAS structural characteristics were quantified using established protocols to identify variables that had the largest effects on the accuracy of model predictions. Our findings were evaluated relative to existing knowledge about environmental microbiology and PFAS transformation pathways to gain insight into compounds and conditions for which experimental data are lacking.

## Materials and Methods

### Database Curation

A PFAS biotransformation database was constructed by curating data from 70 sources published between 2000 and 2026 (Table S1 and Figure S1). From an initial set of 515 raw observations, rigorous preprocessing and quality control yielded a final dataset of 449 observations for 150 compounds (Text S1 and Figure S2). PFAAs were excluded as parent-compound observations because the database was designed to evaluate precursor biotransformation; however, PFAAs identified as transformation products were retained as evidence supporting precursor transformation. To capture condition-dependent precursor fate, each record defined an individual compound-condition-study combination, preserving observations of identical structures across disparate matrices. Observations were binary-classified based on explicit, literature-validated evidence: a positive outcome (“Yes”) required statistically significant parent compound loss accompanied by either confirmed identification of transformation products or a statistically significant increase in previously detected transformation products. Evidence was established using analytical approaches employed in the study, including LC-MS/MS, suspect and non-target HRMS screening, TOP assay,^31–33^ combustion ion chromatography (CIC), and other complementary methods. Following the data curation principles outlined by Fenner *et al.* (2021),^34^ ambiguous observations or those for which results were confounded by abiotic loss mechanisms (e.g., sorption, volatilization)^35, 36^ were excluded from the analysis. Comprehensive protocols governing literature selection, quality control, preprocessing, outcome encoding, and descriptor harmonization are provided in Text S1.

### Descriptor Generation

Each database observation was characterized using three complementary descriptor groups: general molecular, PFAS-specific, and environmental parameters (Table S2). General molecular descriptors representing transport and physicochemical properties (e.g., molecular weight, log *P*, topological polar surface area, hydrogen bonding capacity, and structural flexibility) were computed from verified SMILES strings using RDKit (version 2026.03.3).^37^ This general feature space was limited to a compact, non-redundant subset, thereby mitigating high-dimensional overfitting from RDKit’s pool of over 200 descriptors. To capture properties of perfluoroalkyl compounds that conventional quantitative structure-activity relationships (QSARs) omit,^29^ PFAS-specific structural metrics were manually assigned.^38, 39^ These descriptors included PFAS subclass, charge category, ionizability, perfluorinated carbon count, and the ratios of fluorine to carbon atoms (F:C) and C–H to C–F bonds (C–H:C–F) across the molecule. We defined the reactive carbon count as the number of carbon atoms that bore at least one hydrogen or were directly bonded to a heteroatom other than fluorine. Each qualifying carbon atom was counted once. This characteristic served as a measure of potentially transformable carbon sites.^7, 40, 41^ Environmental descriptors were standardized to describe experimental conditions. Environmental model inputs included redox condition, inoculum type, matrix type, PFAS spiking phase, and the numerical solid-to-liquid ratio. Solid-phase categories were used only for subgroup analyses and visualization. Pairwise Pearson correlations among numerical descriptors were examined to assess and mitigate multicollinearity prior to model training (Figure S3). To minimize feature redundancy and optimize logistic regression stability, highly correlated descriptor pairs (e.g., |*r*| > 0.85) were systematically screened and filtered during feature preprocessing. Detailed operational definitions, descriptor calculation formulas, and criteria for standardizing environmental categories across studies are provided in Text S2.

### Machine Learning Model Development

Logistic Regression,^42^ Random Forest,^43^ Extreme Gradient Boosting (XGBoost),^44^ and a Super Learner stacked ensemble that combined predictions from Logistic Regression, Random Forest, and XGBoost using optimized non-negative weights^45^ were evaluated for binary prediction of PFAS biotransformation using the full descriptor set. Model performance was assessed using stratified nested cross-validation, comprising five outer folds for held-out observation-level evaluation and three inner folds for hyperparameter tuning. Stratification preserved the proportions of biotransformed and non-biotransformed observations across folds. Within each outer training partition, randomized search was used to evaluate 15 candidate hyperparameter combinations using mean inner-fold ROC-AUC as the selection criterion. This separation of tuning and evaluation reduced the risk of performance inflation arising from hyperparameter selection, while three-fold inner cross-validation balanced computational cost with evaluation across multiple training-validation partitions. All data-dependent preprocessing operations were fitted within the corresponding training partitions.

Predictive performance was summarized as the mean ± standard deviation across the five outer folds, with emphasis on ROC-AUC, F1 score, and balanced accuracy. These metrics characterize complementary aspects of performance: threshold-independent discrimination, the balance between precision and recall for the positive class, and classification performance weighted equally across the two outcome classes, respectively. Threshold-dependent metrics were calculated using the standard decision threshold of 0.5.^46^ To assess the incremental contribution of descriptor groups, XGBoost models were additionally evaluated using four progressively expanded feature sets: (i) RDKit-derived molecular descriptors, (ii) RDKit-derived plus PFAS-specific descriptors, (iii) RDKit-derived plus environmental descriptors, and (iv) the full descriptor integrating RDKit-derived, PFAS-specific, and environmental descriptors.

Generalization to previously unseen compounds was further assessed using compound-group nested cross-validation with five outer folds and three inner folds. Canonical SMILES strings served as grouping identifiers, ensuring that observations of the same compound remained together in both outer and inner partitions. The four XGBoost descriptor sets were compared using identical group-based splits. Model implementation, preprocessing, hyperparameter search spaces, and cross-validation procedures are detailed in the Supporting Information (Text S3; Table S3).

### Model Interpretation

The final XGBoost model was interpreted using SHapley Additive exPlanations (SHAP)^47^ to quantify global feature importances and evaluate the directionality of individual feature contributions. For categorical variables, average SHAP contributions were calculated within each category to summarize their influence on model predictions. Positive and negative values indicate increased and decreased predicted biotransformation probability, respectively. For numerical descriptors, SHAP dependence plots were used to assess the likelihood of non-linear relationships and directionality with predicted biotransformation probabilities. Detailed procedures for SHAP analysis are available in Text S4.1.

To relate model outputs to empirical coverage across PFAS subclasses and environmental conditions, subclass-condition coverage plots were constructed for redox condition and solid-to-liquid regime. For combinations containing observations (*n* > 0), the original compound- and experiment-specific inputs were retained, and observed Yes/No proportions were displayed together with the arithmetic mean of observation-level out-of-fold XGBoost probabilities. Each observation was predicted by an outer-fold model that excluded it from training. For combinations without observations (*n* = 0), exploratory benchmark predictions were generated using a representative compound from each subclass under fixed environmental conditions and were averaged equally across the five fitted outer-fold XGBoost pipelines. These empty-cell predictions were used to identify untested subclass-condition combinations and generate hypotheses; they were not treated as out-of-fold validation or controlled estimates of environmental effects. Detailed procedures for observation grouping, benchmark construction, and model averaging are provided in Text S4.2.

## Results and Discussion

### Database Composition and Experimental Coverage

By structuring the database around compound-condition-study combinations rather than chemical structures, the dataset captures the effect of experimental parameters like sorption and terminal electron acceptors on biotransformation. The curated database spans a wide range of PFAS structural subclasses, charge categories, terminal electron acceptor types, and solid matrices (Figure 1). Fluorotelomer carboxylates, fluorotelomer alcohols, and sulfonamidoamine precursors account for over half of the observations (26.7%, 12.7%, and 12.0%, respectively), while subclasses such as chlorinated PFAS were too sparse for robust subclass-level evaluation (*n* < 10). Similarly, studies conducted under aerobic conditions or that employed slurries (i.e., solid-to-liquid ratios ranging from 0.01-1 g mL^-1^) were more common than anaerobic studies or studies using moist solids.

**Figure 1.**
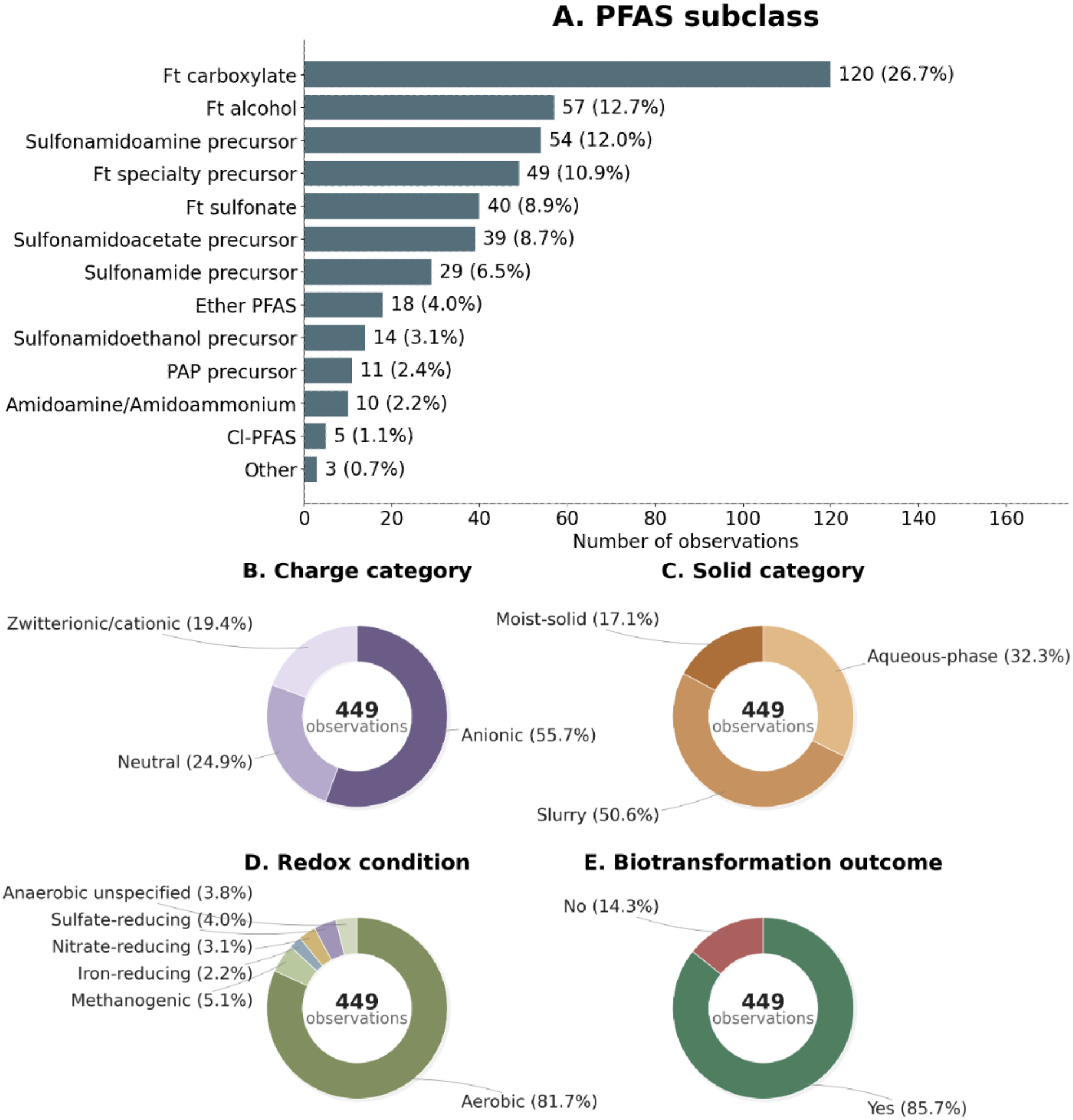
Composition of the 449 observations in the PFAS biotransformation database by (A) PFAS subclass, (B) charge category, (C) solid category, (D) redox condition, and (E) biotransformation outcome. Detailed distributions of additional parameters are provided in Table S5.

### Model Performance

Model performance was evaluated across four machine learning architectures: Logistic Regression, Random Forest, XGBoost, and a Super Learner stacked ensemble (Figure S4 and Table S4). Evaluating predictive skill in the presence of severe class imbalance, where 85.7% of curated observations represent biotransformation, requires benchmarking against uninformative reference baselines to contextualize standard metrics. Because of this asymmetry, threshold-dependent metrics can be deceptively inflated; for instance, a majority-class baseline strategy that predicts biotransformation for all instances achieves an F1-score of 0.923 and accuracy of 0.857, yet fails to identify compounds that are not amenable to biotransformation (specificity = 0.000, balanced accuracy = 0.500; Table S4).

All trained machine learning models exceeded the reference baselines in ROC-AUC and balanced accuracy (Table S4). Among the candidate models, XGBoost was selected as the primary architecture because it provided the best balance between overall discrimination and minority-class identification. Although Random Forest and the Super Learner ensemble achieved marginally higher ROC-AUC and recall values, their performance was skewed toward the majority class, resulting in substantially lower specificity (0.560 and 0.591, respectively) and weaker capability to resolve non-biotransformed instances. In contrast, XGBoost achieved the highest overall balanced accuracy (0.821 ± 0.065) and robust specificity (0.731 ± 0.154) while maintaining high precision and ROC-AUC. Consequently, XGBoost produced fewer false-positive predictions and was selected for additional analysis.

### Application to PFAS Not Included in the Database

This model development was used to predict biotransformation across varying experimental conditions for the 150 PFAS structures represented in the curated database rather than a previously unseen PFAS. To evaluate model transferability to novel PFAS structures, we conducted a compound-grouped cross-validation where all observations of a given compound were excluded from model training (Text S3.4). Under these conditions, XGBoost maintained reasonable overall discrimination (ROC-AUC = 0.775 ± 0.135; Figure S5). However, its capability to resolve non-biotransformed instances dropped substantially, yielding a specificity of only 0.403 ± 0.251 (Figure S5). This performance drop demonstrates that while the model successfully generalizes positive biotransformation trends, accurate identification of non-transformable PFAS outside of the training dataset requires further expansion of structural diversity and negative training examples in future versions of the training database. Consequently, the current model is recommended primarily for screening condition-dependent fate within the spanned chemical space.

### Descriptor-Set Comparison

To test the hypothesis that PFAS-specific chemical and environmental descriptors improve prediction beyond a model that only considered general molecular descriptors, feature-set analysis was performed using the XGBoost classifier (Figure 2). A model trained with RDKit-derived general molecular descriptors alone achieved a baseline ROC-AUC of 0.831 ± 0.078, an F1 score of 0.854 ± 0.029, and a balanced accuracy of 0.756 ± 0.085, suggesting that intrinsic structural descriptors capture substantial variation associated with reported biotransformation outcomes. Adding PFAS-specific and environmental descriptors further improved performance across outer folds. For the full descriptor model, the F1 score, recall, accuracy, and balanced accuracy all improved while maintaining comparable ROC-AUC and high precision. Performance increased across most outer folds for ROC-AUC, F1 score, recall, and accuracy relative to the RDKit-only model (Figure 2). This performance gain stemmed largely from an increased recall (0.779 ± 0.038 to 0.912 ± 0.047), which occurred as the model maintained high precision (> 0.940). Although specificity increased markedly upon incorporating PFAS-specific descriptors (from 0.732 to 0.779), the subsequent addition of environmental descriptors led to a decrease back to 0.731. The lower and more variable specificity reflects the limited number of non-biotransformed observations in the dataset.

**Figure 2.**
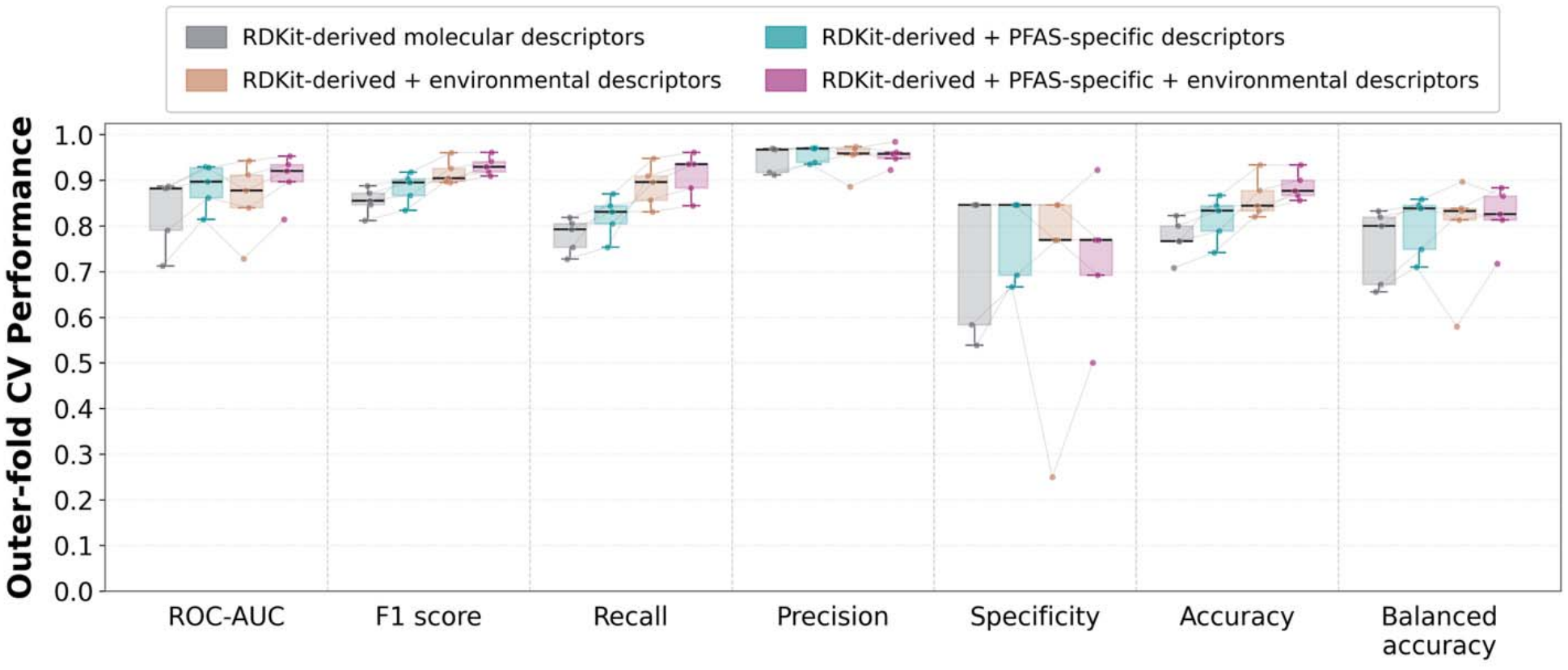
Incremental impact of descriptors on XGBoost performance. Boxplots display out-of-fold performance metrics across four feature set configurations evaluated using stratified 5-fold outer, 3-fold inner nested cross-validation. Boxes represent the interquartile range (IQR; 25^th^-75^th^ percentiles) with median lines; whiskers denote full ranges; data points indicate individual outer-fold validation scores (*n* = 5); and light grey lines connect paired fold scores across configurations. Summary statistics (mean ± standard deviation) are provided in Figure S6.

### Feature Contributions to Model Predictions

Consistent with the performance gains observed upon incorporating domain-specific features (Figure 2), SHAP analysis identified PFAS-specific structural metrics and environmental parameters among the highest-ranked contributors to model predictions (Figure 3). Key influential predictors included reactive carbon count, PFAS subclass, molecular charge, redox condition, fraction of sp^3^ hybridized carbons, molecular weight, and solid-to-liquid ratio.

**Figure 3.**
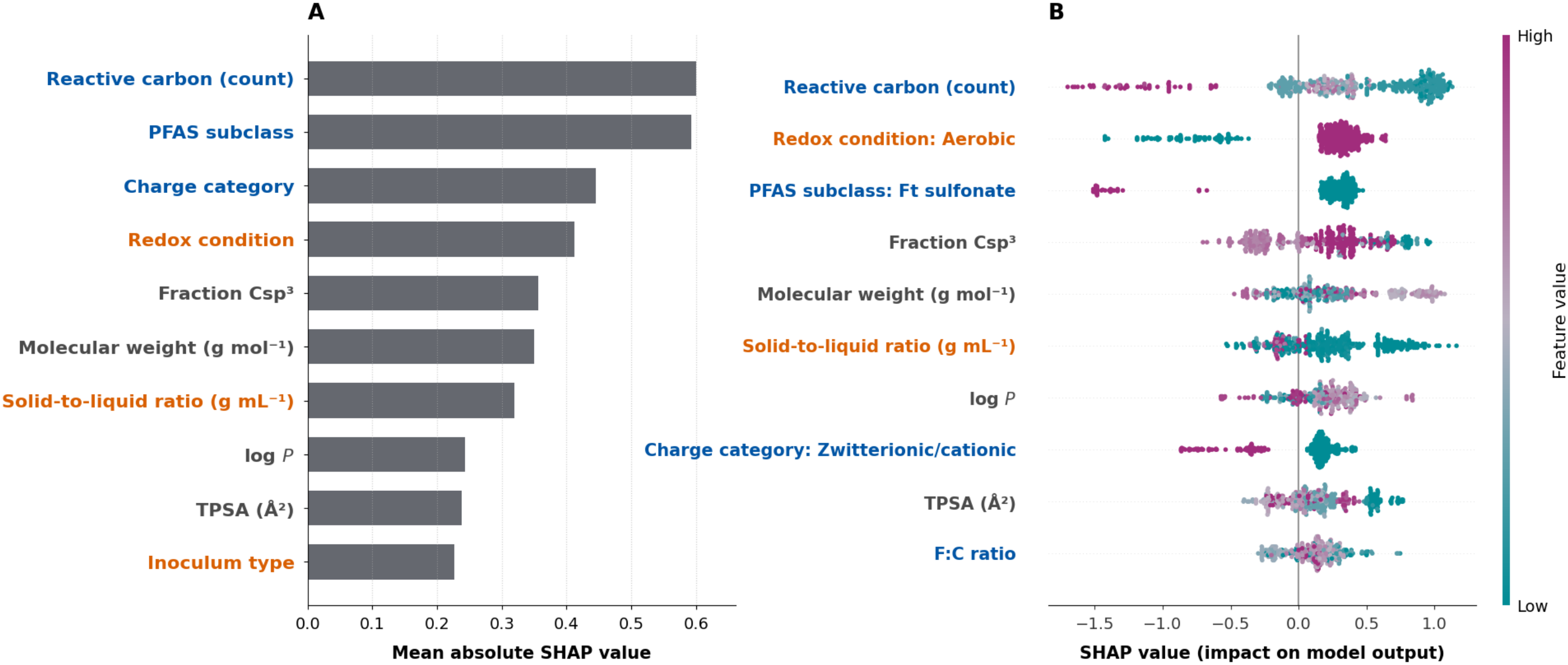
Global importance and directional impacts of key predictors on predicted biotransformation probabilities derived from SHAP analysis. (A) Global feature importance ranking based on mean absolute SHAP values, highlighting the predictors with the largest mean absolute SHAP values. (B) SHAP beeswarm plot displaying the distribution and directionality of feature impacts across individual observations. Each point represents a single observation, positioned horizontally by its SHAP value; positive values increase predicted biotransformation probability, whereas negative values decrease it. Point color corresponds to feature magnitude (teal: low value/absence; purple: high value/presence). *y*-axis label color coding highlights feature categories: blue denotes PFAS-specific descriptors; orange denotes environmental and experimental descriptors; black denotes RDKit-derived descriptors.

Reactive carbon count was the highest-ranked numerical feature (Figure 3). Compounds with seven or fewer reactive carbons generally showed positive SHAP contributions, whereas contributions declined at higher reactive carbon counts (Figure S7A). Reactive carbons have been associated with sites susceptible to microbial transformation,^9, 48–52^ although the decline at higher values may also reflect correlated structural properties rather than a direct effect of carbon number alone.

Among categorical descriptors, PFAS subclass and charge category had the largest SHAP contributions (Figure 3A). The SHAP summary beeswarm plot (Figure 3B) shows the direction and distribution of their contributions to model predictions. Specific PFAS subclasses exhibited different SHAP patterns: for instance, most fluorotelomer sulfonates and ether PFAS had negative SHAP contributions, whereas sulfonamidoamine precursors displayed positive contributions. Neutral PFAS generally exhibited positive SHAP contributions, whereas cationic/zwitterionic PFAS mostly had negative contributions. Observation-level out-of-fold predictions (Figure S8) also showed that cationic/zwitterionic PFAS contained the highest proportion of non-transformed observations (28 of 87; 32.2%), compared with anionic PFAS (34 of 250; 13.6%) and neutral PFAS (2 of 112; 1.8%). Because only two observations for the same neutral compound (EtFOSE) were classified as non-transformed, comparisons involving neutral PFAS should be interpreted cautiously. Together, these patterns are consistent with the hypothesis that charge-dependent sorption and bioavailability contribute to differences in PFAS transformation outcomes.

Experimental variables also contributed strongly to model predictions. Aerobic conditions were associated with positive SHAP values (Figure 3B), consistent with the expectation that precursors are more readily transformed by organisms that use oxygen as a terminal electron acceptor.^17, 53, 54^ Inoculum type also responded according to expectations about the role of community diversity on biotransformation potential (Figure 3A): for example, pure cultures generally showed negative SHAP contribution, whereas experiments in which mixed cultures derived from soil and sediments were used exhibited positive SHAP values.

### Solid Loading and Molecular Charge

Among the environmental conditions, solid-to-liquid ratio showed one of the clearest associations with model predictions. SHAP contributions became progressively more negative with increasing solid loading (Figure S7D), shifting from positive contributions in aqueous incubations (< 0.01 g mL^-1^) to negative contributions in moist-solid systems (≥ 1.0 g mL^-1^). The magnitude of this decrease differed across molecular charge classes (Figure 4 and Figure S9). Zwitterionic and cationic PFAS showed the largest decrease in SHAP contribution with increasing solid loading (ΔSHAP = -0.829 log-odds), while neutral and anionic PFAS showed smaller decreases (ΔSHAP = -0.690 and -0.562 log-odds, respectively). These charge-dependent patterns are consistent with reported differences in solid-phase sorption among PFAS charge classes, suggesting that solid loading may be particularly important for predicting the biotransformation of strongly sorbing PFAS.^8, 55^ In aerobic microcosms at a fixed solid-to-liquid ratio of 0.1 g mL^-1^, anionic 6:2 FtTAoS desorbed and underwent nearly complete biotransformation, whereas more than 99% of zwitterionic AmPr-FHxSA remained associated with solids after 308 days and only trace amounts of its transformation product FHxSA accumulated.^56^

**Figure 4.**
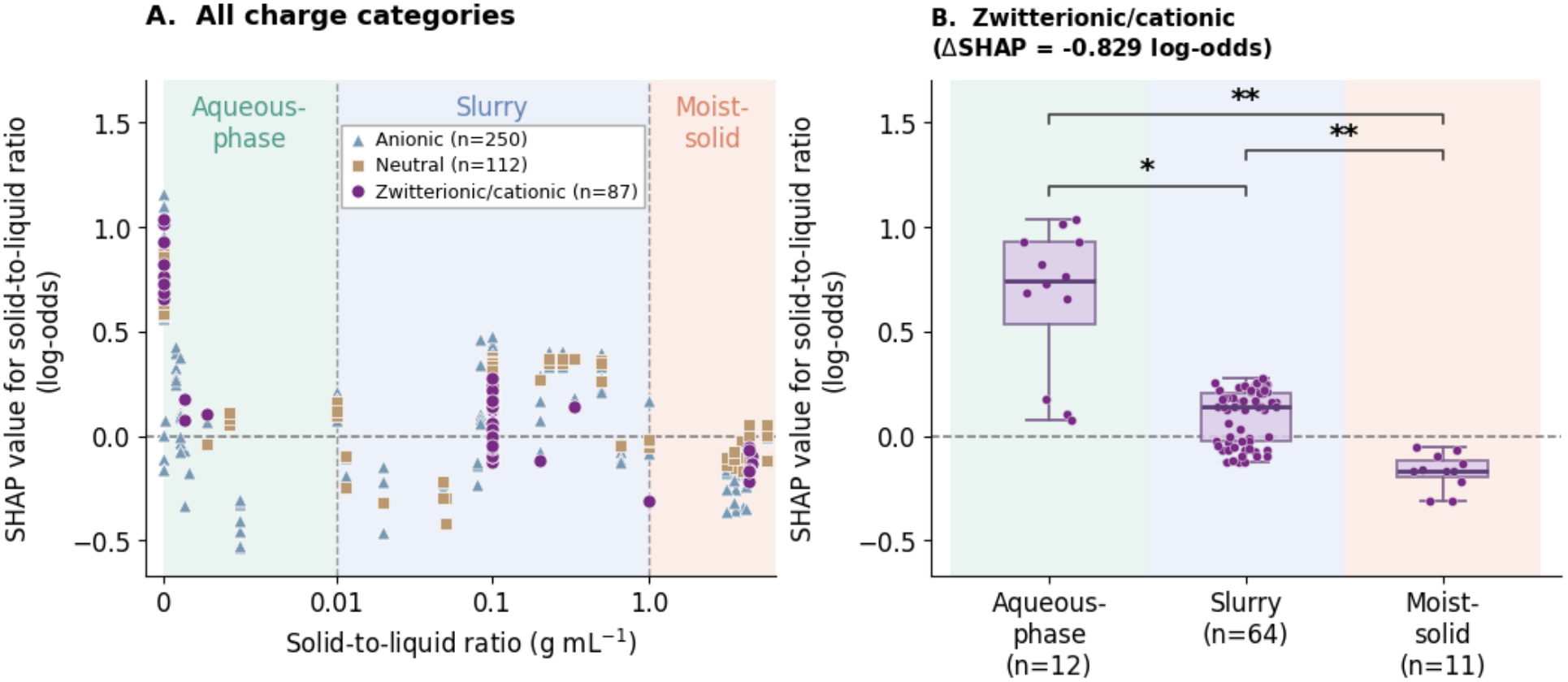
Charge-dependent effects of solid-to-liquid ratio on PFAS biotransformation predictions. (A) SHAP values for solid-to-liquid ratio across charge categories (anionic, grey; neutral, beige; zwitterionic/cationic, purple) on a symmetrical logarithmic scale. Background shading separates aqueous-phase (<0.01 g mL^-1^), slurry (0.01-1.0 g mL^-1^), and moist-solid (≥ 1.0 g mL^-1^). (B) Group-wise comparisons for zwitterionic/cationic PFAS (*n* = 87). Boxplots show the median (horizontal line), interquartile range (25th–75th percentiles, box), and 1.5× interquartile range (whiskers), with individual data points overlaid as purple circles. Annotated ΔSHAP indicates the mean contribution difference between moist-solid and aqueous regimes (log-odds). Brackets indicate Holm-adjusted pairwise comparisons using two-sided Welch’s *t*-tests (\**p* < 0.001, \*\**p* < 0.0001), testing the null hypothesis (*H*_0_) that the mean SHAP contributions of the solid-to-liquid ratio are equal between the two regimes being compared. Sample sizes were 12, 64, and 11 for the aqueous-phase, slurry, and moist-solid regimes, respectively.

A complementary coverage analysis showed that aqueous-phase and slurry incubations accounted for most observations, whereas moist-solid conditions were less well represented for many PFAS subclasses (Figure S10). This imbalance limits direct comparison of transformation outcomes across solid regimes and reinforces the need for matched experiments that vary solid loading while holding compound identity, inoculum, and redox condition constant.

### PFAS Subclass Coverage Across Redox Conditions

Observed outcomes and model predictions were summarized by PFAS subclass and detailed redox condition to identify compound-condition combinations that warrant further study (Figure 5). For combinations containing observations, the inner ring of the circles shows the observed outcomes while the outer rings show the mean out-of-fold predictions of biotransformation probabilities calculated from the original compound- and experiment-specific inputs. For combinations without observations, white centers indicate the absence of observations, while the outer rings show exploratory benchmark predictions for representative compounds under fixed environmental conditions. The sizes of the circles are proportional to the number of observations. The outer rings show mean out-of-fold predictions for combinations with observations and exploratory benchmark predictions for combinations without observations. Because these predictions use different compound and environmental inputs, comparisons between the two do not isolate the effects of redox conditions on biotransformation.

**Figure 5.**
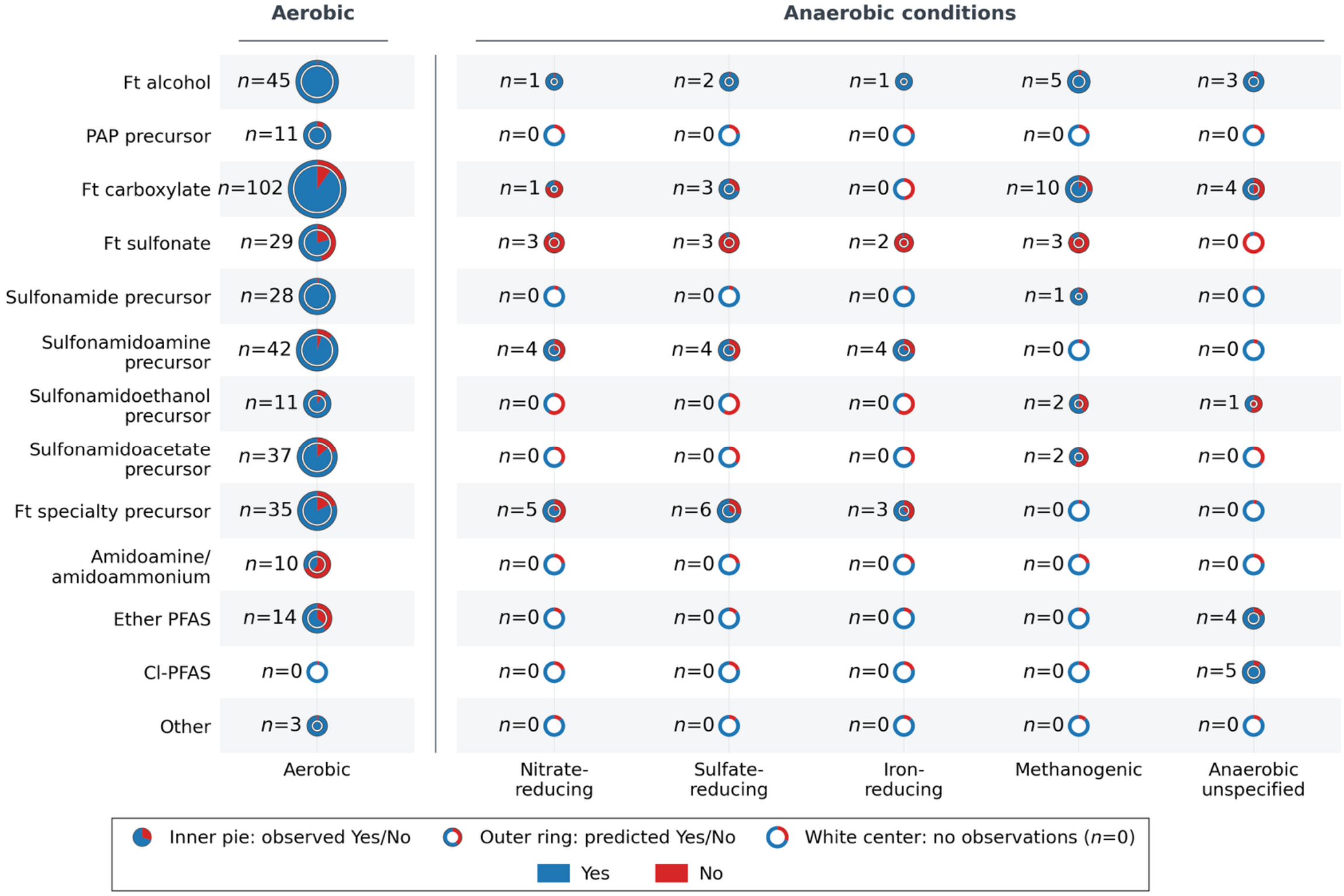
Observed biotransformation outcomes, model predictions, and data coverage across PFAS subclasses and redox conditions. Inner pies show the observed proportions of positive and negative biotransformation outcomes, and inner-pie area is proportional to the number of observations. Outer rings represent predicted probabilities, showing the arithmetic mean of out-of-fold XGBoost probabilities. White centers denote subclass-redox combinations with no empirical observations (*n* = 0); their outer rings show exploratory benchmark predictions for a representative compound under a common benchmark environment selected to hold non-target variables constant: soil/sediment matrix, soil/sediment microbiome, liquid-spiked PFAS exposure, and a representative slurry solid-to-liquid ratio of 0.1 g mL^-1^, with redox condition varied according to the corresponding column.

Aerobic studies accounted for most of the available observations, whereas many anaerobic condition combinations were limited to three or fewer observations or were not represented at all. Fluorotelomer sulfonates were among the compound subclasses that included multiple redox regimes exhibiting experimental outcomes with both positive and negative biotransformation outcomes. Fluorotelomer alcohols—a class that also included data under different redox conditions—were predominantly associated with positive biotransformation results. Because many anaerobic subclass-condition combinations contained few observations, their mean out-of-fold probabilities are sensitive to results of single studies and should be interpreted as being suitable for hypothesis generation rather than conclusive evidence of biotransformation under specific redox conditions.

The observation that fluorotelomer sulfonates undergo biotransformation only under aerobic conditions exemplifies the need to include information on redox conditions in predictive models. The tendency of this class of PFAS to resist biotransformation under anaerobic conditions may help explain the frequent detection of 6:2 FTS and other FTS in field samples.^57–59^ Matched microcosm experiments using the same compound across terminal electron acceptor, solid-loading, and inoculum conditions could test whether the observed variability in compound occurrence reflects redox-dependent microbial activity, limited bioavailability, or other differences among experimental systems.

The unrepresented subclass-redox combinations also provide insight into additional research needs. Obtaining data to fill the empty cells in Figure 5 would greatly improve the model, even if the experimental results include negative outcomes. Studies of biotransformation potential that evaluate the same precursor under aerobic, nitrate-reducing, sulfate-reducing, iron-reducing, and methanogenic conditions would be very useful to efforts to assess whether the observed redox condition dependence extends to other compound subclasses. Together, redox-associated patterns in the full dataset (Figure S11) and differences in predictive performance across PFAS subclasses (Table S6) motivate targeted experiments to test whether other PFAS subclasses are also less readily biotransformed under anaerobic conditions.

### Environmental Implications

Due to limitations in the amount of available data, the current version of the model is best used to prioritize compound-condition combinations meriting further investigation. Within the chemical and experimental space represented in the database, the model identified associations among variables including molecular structure, redox condition, charge, and solid loading that can motivate further laboratory studies of biotransformation and generate hypotheses about the environmental persistence of specific PFAS compounds.

Results from the model also suggest that results of laboratory experiments conducted at low solids-to-water ratios may not provide results that are directly applicable to conditions encountered in soil and groundwater. This is especially true for cationic and zwitterionic precursors because sorption of these compounds may limit the ability of microbes to access the compounds. Organic matter concentration and mineral composition were not reported consistently enough to include them as model descriptors. Nevertheless, the charge-dependent relationship between solid loading and biotransformation observations suggests that the presence of organic-rich solids may reduce bioavailability of PFAS. Microcosm studies that independently vary solid loading and organic matter quantity and composition under otherwise matched conditions are needed to better understand these effects. Charge-resolved precursor fractions obtained by mixed-mode SPE/TOP analysis^60^ could help determine whether precursor pools exhibiting cationic or zwitterionic behavior are more persistent in particulate organic matter-rich environments.

Model outputs also lead to a complementary hypothesis: the frequent detection of 6:2 FTS in soil and groundwater may be related to environmental conditions. Field measurements that combine targeted precursor analysis and transformation-product measurements with characterization of solid loading and organic matter could be used to test this hypothesis and to help identify environmental conditions that constrain the biotransformation of 6:2 FTS and related fluorotelomer sulfonates.

Our analysis also identified limitations in available data that constrain the model’s predictive performance. The model was constrained by the limited number of reports of negative biotransformation outcomes and paucity of experimental results from anaerobic systems. Furthermore, many authors did not report information that could be used by the predictive model, such as mass balances, transformation rates, product yields, organic matter properties, strain-level identities, or primary carbon substrates. For example, 18.8% of observations of compounds classified as being resistant to biotransformation were derived from incubations shorter than 30 days, raising the possibility that some negative outcomes may reflect insufficient reaction time rather than intrinsic persistence. Future studies should report common experimental metadata, evaluate parent depletion together with product formation, and use incubation periods appropriate for the transformation processes being studied. As more structurally diverse compounds and well-characterized negative outcomes are added, compound-grouped cross-validation will provide a more reliable assessment of model transferability and support the development of models for screening PFAS not represented during training. Digital infrastructure and data-curation initiatives such as enviPath-PFAS^22–24^ can support more consistent reporting and compilation of these data.

More broadly, the workflow used here, curating heterogeneous literature data, identifying compound-condition interactions, and translating model outputs into experiments, could be applied to other contaminant classes whose transformation depends jointly on molecular structure, bioavailability, and environmental conditions.

## Supporting Information

The literature-derived database and analysis notebooks are available on GitHub (https://github.com/hyoon-research/PFAS-Biotransformation-ML). The repository includes the observation-level source data, reference index, data dictionary, notebooks for data preprocessing and model analyses, and manuscript figures. Source-level metadata and observation counts for the initial compilation are provided in Table S1, and distributions before and after preprocessing are summarized in Table S5. A summary of acronyms is provided in Table S7.

