## Supporting Information for "The Effect of Molecular Structure and Environmental Conditions on PFAS Biotransformation: A Literature-Derived Machine Learning Analysis"

United States

^2^College of Computing, Data Science, and Society

University of California, Berkeley

Berkeley, CA 94720

United States

^*^Corresponding author email: [h_yoon@berkeley.edu](mailto:h_yoon@berkeley.edu)

**Summary of Content:**

**37 Pages, 4 Texts, 11 Figures, 7 Tables**

**Text S1. Literature Selection and Database Curation**

**Text S1.1. Literature Selection.** Published studies reporting PFAS biotransformation under environmentally relevant or engineered biological conditions were identified through literature searches using Web of Science, Scopus, Google Scholar, and enviPath database.^1, 2^ Search terms included combinations of PFAS, per- and polyfluoroalkyl substances, biotransformation, biodegradation, microbial transformation, precursor transformation, and names of individual PFAS subclasses (e.g., fluorotelomer alcohols, fluorotelomer sulfonates, fluorotelomer sulfonamides, and perfluoroalkyl phosphates). Additional publications were identified through reference lists of review articles and primary studies.

Studies were included when they (i) experimentally evaluated PFAS biotransformation, (ii) reported sufficient information to identify the parent PFAS compound and experimental conditions, and (iii) allowed assignment of a binary biotransformation outcome. Studies investigating aerobic, nitrate-reducing, iron-reducing, sulfate-reducing, methanogenic, mixed anaerobic, or other biologically active systems were included, encompassing pure cultures, enrichment cultures, activated sludge, and soil systems. Studies focused exclusively on abiotic degradation processes (e.g., advanced oxidation, photolysis, electrochemical oxidation, or thermal destruction) were excluded.

**Text S1.2. Observation-Level Database Structure.** The database was organized using an observation-level framework, in which each observation represented a unique combination of PFAS compound, experimental condition, and study. Consequently, repeated observations of the same PFAS under different environmental conditions (e.g., redox regime, matrix, inoculum, exposure mode, or solid loading) were retained as independent observations because they represented distinct biotransformation observations rather than replicate measurements. This framework was selected because the primary objective of the study was to predict reported biotransformation outcomes for specific compound-condition combinations rather than to infer intrinsic transformability of previously unseen PFAS compounds. Accordingly, the database preserves environmental variability reported across the literature while avoiding aggregation of observations obtained under substantially different experimental conditions.

**Text S1.3. Outcome Encoding and Assignment of Biotransformation Criteria.** Each observation was assigned a binary biotransformation outcome based on the interpretation presented in the original publication. Observations were classified as biotransformed (“Yes”) strictly when the study reported explicit evidence of statistically significant parent compound loss coupled with transformation product (TP) formation under the tested conditions. Parent loss and product identification were established using analytical methods reported in the original studies, including targeted LC-MS/MS, suspect or non-target HRMS screening, TOP assay, combustion ion chromatography (CIC), fluoride-release measurements, or other study-specific analytical approaches. Observations were classified as non-biotransformed (“No”) when studies reported no measurable parent transformation or concluded that biotransformation did not occur despite active biological incubation. Observations were excluded from the database when apparent parent losses could not be distinguished from non-biological processes such as abiotic sorption or volatilization, when TP evidence was insufficient to support the assignment, or when experimental controls were inadequate or results remained ambiguous.

**Text S1.4. Handling of Intermediate Transformation Products.** Transformation intermediates were included as independent observations only when they were intentionally evaluated as parent compounds under defined experimental conditions. In contrast, intermediates detected solely as products formed during transformation of another precursor were not assigned separate positive biotransformation outcomes unless their subsequent transformation (or lack of transformation) was explicitly investigated. This distinction ensured that each observation represented an experimentally evaluated parent compound rather than an inferred reaction step within a transformation pathway.

**Text S1.5. Quality Control, Data Preprocessing, and Descriptor Verification.** Chemical structures, compound names, and SMILES strings were manually verified before descriptor generation. PFAS subclasses and curated chemical descriptors were independently assigned using structural information reported in the original publications, supplemented by publicly available chemical databases when necessary. Environmental descriptors were standardized across studies using consistent categorical definitions to minimize differences in terminology. The curated database was manually reviewed for duplicate observations, inconsistent descriptor assignments, and discrepancies between reported experimental conditions and assigned categories. Identified inconsistencies were resolved by re-examining the original publications.

Following manual curation, observations with explicitly recorded binary biotransformation outcomes (“Yes” or “No”) were retained for modeling. Valid SMILES strings were converted to canonical representations using RDKit to harmonize alternative representations of the same molecular structure. Exact duplicate rows were subsequently removed based on all database fields after SMILES canonicalization. Deduplication was therefore performed at the observation level rather than solely by chemical identity, preserving distinct experimental observations for the same compound. These steps yielded a modeling dataset of 449 observations representing 150 unique PFAS compounds from the initially compiled 515 observations. RDKit-derived molecular descriptors and calculated PFAS-specific structural descriptors were generated from the canonicalized structures when the required descriptor columns were unavailable.

Further preprocessing was performed within the model-training pipelines and fitted exclusively to the relevant training partition during inner-loop tuning and outer-loop evaluation. Numerical descriptors were filtered using an absolute Pearson correlation threshold of 0.85 and standardized to zero mean and unit variance; categorical descriptors were one-hot encoded, with unseen categories ignored during transformation. Median and mode imputation steps were retained for numerical and categorical descriptors, respectively, but no imputation was required because all model inputs were complete across the 449 retained observations. Dataset-wide descriptor correlations are presented in **Figure S3** for descriptive purposes only. For compound-group cross-validation, canonical SMILES served as grouping identifiers to keep observations of the same compound within the same fold in both outer and inner splits.

**Text S2. Descriptor Generation and Assignment**

**Text S2.1 General Molecular Descriptors.** General molecular descriptors were calculated directly from curated SMILES strings using RDKit (version 2026.03.3).^3^ These descriptors were selected because they are widely used in cheminformatics and quantitative structure–activity/property relationship (QSAR/QSPR) studies to represent molecular size, hydrophobicity, polarity, flexibility, and hydrogen-bonding characteristics.^4^ The descriptor set included molecular weight, octanol-water partition coefficient (log *P*), topological polar surface area (TPSA), hydrogen bond donor count, hydrogen bond acceptor count, rotatable bond count, heavy atom count, ring count, and fraction Csp^3^ (**Table S2**). Descriptors were calculated using default RDKit implementations without further optimization.

**Text S2.2 PFAS-Specific Chemical Descriptors.** To complement conventional molecular descriptors, PFAS-specific descriptors were curated from reported structures or calculated from canonical SMILES, as specified in **Table S2**. These descriptors were designed to capture features previously associated with PFAS environmental behavior and biotransformation, including functional group identity, fluorination extent, molecular charge, and the presence of potentially transformable carbon atoms.

- **PFAS subclass.** Each compound was assigned to a PFAS subclass based on its dominant functional group and molecular structure reported in the original publication.^5, 6^ Subclass definitions followed commonly accepted PFAS classification schemes while grouping structurally similar compounds into categories relevant to microbial biotransformation (**Table S2**). Examples include fluorotelomer alcohols, fluorotelomer sulfonates, fluorotelomer sulfonamides, sulfonamidoethanols, sulfonamidoacetates, fluorotelomer carboxylates, polyfluoroalkyl phosphate esters (PAPs), chlorinated PFAS, ether PFAS, amidoamine/amidoammonium compounds, and fluorotelomer specialty precursors. **Fluorotelomer specialty precursors** were defined as fluorotelomer-based precursor compounds containing noncanonical head groups or side-chain functionalities that did not fit into the major fluorotelomer alcohol, sulfonate, sulfonamide, sulfonamidoethanol, sulfonamidoacetate, or carboxylate categories but retained a polyfluoroalkyl fluorotelomer backbone. Two compounds (PFHxSi and PFBSi) that did not fall into these subclasses were classified as “Other.”
- **Charge category.** Charge category was assigned according to the predominant ionic form expected under environmentally relevant pH conditions. For model development, charge categories were consolidated into anionic, neutral, and zwitterionic/cationic groups to maintain sufficient representation within each category. Charge assignment was based on reported functional groups and published p*K*_a_ information when available.
- **Ionizability.** Ionizability describes whether a PFAS contains functional groups capable of protonation or deprotonation under environmentally relevant conditions. Compounds were classified as ionizable or non-ionizable according to their chemical structure rather than predicted speciation at a specific pH.
- **Perfluorinated carbon count.** Perfluorinated carbon count was defined as the number of fully fluorinated carbon atoms within the PFAS backbone and was manually verified from the molecular structure.
- **Fluorine-to-carbon ratio.** The fluorine-to-carbon (F:C) ratio was calculated from the total numbers of fluorine and carbon atoms present in each molecule using:

F:C = $\frac{N_{F}}{N_{C}}$	(Equation S1)

**where *N*_F_ and *N*_C_ represent the numbers of fluorine and carbon atoms, respectively.**

- **Carbon-hydrogen to carbon-fluorine ratio.** This descriptor was included to represent the relative abundance of potentially reactive C-H bonds compared with stable C-F bonds. The C-H:C-F ratio was calculated using:

C-H:C-F = $\frac{N_{C-H}}{N_{C-F}}$	(Equation S2)

**where *N*_C−H_ and *N*_C−F_ represent the numbers of carbon-hydrogen and carbon-fluorine bonds.**

- **Reactive carbon count.** Reactive carbon count was defined as the number of carbon atoms containing at least one carbon-hydrogen bond or directly bonded to a heteroatom other than fluorine. Carbon atoms bonded exclusively to fluorine and carbon were not considered reactive. This descriptor provides an operational measure of potentially transformable carbon sites rather than a mechanistic prediction of specific reaction pathways.

**Text S2.3 Environmental Descriptors.** Environmental descriptors were manually extracted from experimental conditions reported in each study. When terminology differed among publications, descriptors were standardized using a common classification scheme to facilitate comparison across studies.

- **Matrix type.** Experimental matrices were grouped into standardized categories including aqueous systems (i.e., no added solids), soils, sediments, and activated sludge (**Table S2**).
- **Inoculum type.** Microbial systems were categorized according to the inoculum used in each study, including pure cultures, mixed cultures, activated sludge microbiomes, and soil/sediment microbiomes.
- **Redox condition.** Reported experimental conditions were manually assigned to one of six redox categories based on the terminal electron-accepting process or cultivation conditions described in the original study: aerobic, nitrate-reducing, iron-reducing, sulfate-reducing, methanogenic, and anaerobic unspecified (**Table S2**). Aerobic systems included oxic incubations and continuously aerated reactors. Anaerobic systems were classified according to the dominant electron-accepting process reported by the original authors. Studies explicitly maintaining anoxic conditions without identifying a dominant terminal electron acceptor were assigned to the anaerobic-unspecified category. Observations for which redox conditions remained ambiguous were excluded from model development. The final model used detailed redox categories rather than a binary aerobic/anaerobic classification because expansion of the curated database substantially improved representation across anaerobic conditions.
- **PFAS spiking phase.** PFAS spiking phase describes how PFAS were introduced into the experimental system and was categorized as spiked aqueous PFAS and sorbed PFAS.
- **Solid-to-liquid ratio**. Solid-to-liquid ratios reported in individual studies were standardized to mass-to-volume ratios (g mL^-1^) whenever possible. When necessary, reported solid mass, liquid volume, water content, and experimental descriptions were used to estimate equivalent solid loadings.
- **Solid category.** To reduce variability arising from differences in reported solid loadings, solid-to-liquid ratios were additionally grouped into three categories:
- Aqueous-phase: *x* < 0.01 (g mL^-1^)
- Slurry: 0.01 ≤ *x* < 1 (g mL^-1^)
- Moist-solid: *x* ≥ 1 (g mL^-1^)

These categories were defined to distinguish suspended aqueous incubations, slurry systems, and unsaturated moist-solid microcosms for subgroup statistical analyses and visualization. Note that solid category was derived strictly for *post-hoc* grouping, data stratification, and visual presentation; it was not included as an input descriptor for machine learning model training, where the solid-to-liquid ratio was incorporated exclusively as a numerical feature.

**Text S2.4 Descriptors Not Included in the Final Model.** Several potentially informative descriptors were considered during database design but were not incorporated into the final model because they were not reported consistently across the curated literature or could not be standardized reliably across studies. These included compound-specific sorption parameters (e.g., *K*_d_ and *K*_OC_), acid dissociation constants (p*K*_a_), pH, dissolved organic carbon concentrations, biomass concentrations, nutrient amendments, and detailed geochemical measurements such as terminal electron acceptor concentrations.

Compound-specific sorption parameters were not included because sorption depends strongly on both PFAS chemistry and matrix composition and is rarely available for the exact PFAS–matrix combinations represented in published biotransformation studies. Likewise, reported or predicted p*K*_a_ values remain uncertain for several PFAS classes and often differ among experimental and computational approaches, limiting their utility as standardized descriptors across a heterogeneous literature dataset.^7, 8^ Environmental variables such as dissolved organic carbon, biomass concentration, and nutrient amendments were also excluded because they were reported inconsistently or using incompatible methodologies across studies.

The final descriptor set was therefore intentionally restricted to variables that could be assigned consistently across the curated database while retaining broad chemical and environmental coverage. Future databases containing more standardized measurements of sorption, aqueous chemistry, and microbial activity may enable incorporation of these descriptors into more mechanistically resolved predictive models.

**Text S3. Machine Learning Workflow**

**Text S3.1 Data Preparation.** Observations labeled as either biotransformed (“Yes”) or non-biotransformed (“No”) were retained for model development. Binary target labels were encoded as 1 (“Yes”) and 0 (“No”). Observations excluded during database curation because biotransformation outcomes could not be confidently assigned were not included in machine learning analyses. Prior to descriptor calculation, all curated SMILES strings were validated using RDKit to ensure that molecular structures could be successfully parsed. Observations containing invalid or missing SMILES were manually reviewed during database curation before descriptor generation.

**Text S3.2 Molecular Descriptor Calculation**. General molecular descriptors were calculated directly from validated SMILES strings using RDKit whenever descriptor values were not already available within the curated database. Descriptor calculations included molecular weight (MolWt), log *P*, TPSA, hydrogen bond donor count, hydrogen bond acceptor count, rotatable bond count, heavy atom count, ring count, and fraction Csp^3^. Descriptor values calculated directly from SMILES were compared with manually curated values during quality control to verify consistency throughout the database.

**Text S3.3 Model Development.** Four supervised classification architectures were evaluated for binary prediction of PFAS biotransformation outcomes: Logistic Regression,^9^ Random Forest,^10^ Extreme Gradient Boosting (XGBoost),^11^ and a Super Learner stacked ensemble.**^12^** Models were developed using the three complementary descriptor groups described above to quantify the incremental contribution of PFAS-specific chemical descriptors and environmental descriptors beyond conventional molecular descriptors. Model development and evaluation were conducted using nested cross-validation, comprising stratified five-fold outer cross-validation and stratified three-fold inner cross-validation. In each outer iteration, four folds were used for model development, while the remaining fold was reserved for performance evaluation. Within the outer training partition, hyperparameters were selected using randomized search with 15 candidate parameter combinations and mean inner-fold ROC-AUC as the optimization criterion. The selected configuration was subsequently refitted on the complete outer training partition and evaluated on the held-out outer fold. Outer-fold observations were not used for hyperparameter selection. Identical cross-validation partitions were used across the models or descriptor sets being compared.

All data-dependent preprocessing operations were incorporated within the training pipelines, including numerical and categorical imputation where required, numerical correlation filtering at an absolute Pearson correlation threshold of 0.85, numerical standardization, and one-hot encoding. These operations were fitted separately within each inner training partition during tuning and refitted on the complete outer training partition before outer-fold evaluation. This procedure prevented information from the corresponding validation or evaluation partitions from influencing preprocessing.

For Logistic Regression, the SAGA solver was used with a maximum of 5,000 iterations. The candidate regularization mixing parameter, L1 mixing ratio, included 0.0, 0.1, 0.3, 0.5, 0.7, 0.9, and 1.0, spanning pure L2 regularization, intermediate elastic-net mixtures, and pure L1 regularization. The inverse regularization strength, *C*, was selected from 20 logarithmically spaced values between 10^-3^ and 10^2^. Random Forest tuning considered the number of trees, maximum tree depth, minimum samples required to split an internal node, minimum samples per leaf, and the number of features considered at each split. XGBoost tuning considered the number of boosting rounds, maximum tree depth, learning rate, row subsampling fraction, and column subsampling fraction. The Super Learner combined out-of-fold predicted probabilities from the three tuned base learners using non-negative ensemble weights constrained to sum to one. Weights were optimized by minimizing binary log-loss using SLSQP within each outer training partition. On average across outer folds, the meta-learner assigned dominant weight to Random Forest (85.55 ± 18.44%), followed by XGBoost (13.45 ± 19.26%) and Logistic Regression (1.00 ± 1.61%). Candidate hyperparameter values are summarized in Table S3.

Random seeds were fixed at 42 for the stratified cross-validation partitions, randomized searches, and model initialization. Class imbalance was addressed using balanced class weights for Logistic Regression and Random Forest. For XGBoost, the positive-class weight was calculated as the ratio of non-biotransformed to biotransformed observations in each outer training partition and held fixed during that partition’s inner-loop search and subsequent refitting. For each outer-fold Logistic Regression model, the selected regularization configuration, *C* value, and numbers of zero and nonzero coefficients were recorded. These diagnostics characterized variation in regularization selection and coefficient sparsity across training partitions. Feature counts referred to the transformed inputs after correlation filtering and one-hot encoding.

Predictive performance was summarized using ROC-AUC, accuracy, balanced accuracy, precision, specificity, recall, and F1 score. Reported values represent the mean ± sample standard deviation across the five outer evaluation folds. ROC-AUC quantifies discrimination between biotransformed and non-biotransformed observations across probability thresholds; it ranges from 0 to 1, with 0.5 indicating chance-level discrimination and 1.0 indicating perfect discrimination. All threshold-dependent metrics were calculated using a predicted-probability cutoff of 0.5, with biotransformation designated as the positive class. Accuracy represents the proportion of correctly classified observations. Balanced accuracy is the average of recall and specificity, assigning equal importance to the two outcome classes. Precision is the proportion of predicted positive observations that were positive, whereas recall is the proportion of observed positive outcomes correctly identified. Specificity is the proportion of observed negative outcomes correctly classified. The F1 score is the harmonic mean of precision and recall.

**Text S3.4** **Compound-Group Cross-Validation as a Sensitivity Analysis.** To evaluate model transferability to previously unseen PFAS structures, we performed compound-group nested cross-validation using XGBoost across four descriptor set configurations: (1) RDKit-derived molecular descriptors alone, (2) RDKit-derived plus PFAS-specific descriptors, (3) RDKit-derived plus environmental descriptors, and (4) the full descriptor set integrating all three feature spaces (**Table S2**, **Figure S5**). In this scheme, all observations sharing the same canonical SMILES were assigned to the same fold, ensuring that held-out testing sets comprised entirely novel chemical structures relative to the training partitions.

Compared with observation-level cross-validation, performance decreased under compound-group cross-validation, reflecting the greater difficulty of predicting outcomes for PFAS structures not represented in the training folds. The full descriptor model yielded an ROC-AUC of 0.775 ± 0.135, F1-score of 0.935 ± 0.029, recall of 0.964 ± 0.034, and balanced accuracy of 0.683 ± 0.127 (**Figure S5**).

With RDKit descriptors alone, mean ROC-AUC was 0.773 ± 0.163 and balanced accuracy was 0.623 ± 0.123. Adding PFAS-specific descriptors yielded the highest mean ROC-AUC (0.802 ± 0.083), specificity (0.430 ± 0.262), and balanced accuracy (0.684 ± 0.138) among the four descriptor sets. Adding environmental descriptors alone to the RDKit set increased mean balanced accuracy to 0.661 ± 0.103, while mean ROC-AUC was 0.763 ± 0.140. The full model had the highest mean recall, F1 score, and accuracy. Its mean balanced accuracy was nearly identical to that of the model combining RDKit and PFAS-specific descriptors.

For the full model, holding out compounds reduced mean specificity from 0.731 to 0.403 and mean balanced accuracy from 0.821 to 0.683 relative to observation-level cross-validation (Figures S5 and S6). Mean recall increased from 0.912 to 0.964. These results indicate that the model had particular difficulty identifying negative outcomes for previously unseen compounds.

**Text S4. Model Interpretation**

**Text S4.1 SHAP Analysis**. Model interpretation was performed using the final XGBoost model trained with the complete descriptor set, consisting of RDKit-derived molecular descriptors, PFAS-specific chemical descriptors, and environmental descriptors. Feature contributions were quantified using SHapley Additive exPlanations (SHAP),^13^ which estimate the contribution of each descriptor to individual model predictions relative to the average model output.

Global feature importance was calculated as the mean absolute SHAP value for each descriptor across all observations in the curated database. Higher mean absolute SHAP values indicate descriptors with greater overall influence on model predictions, irrespective of whether the contribution increased or decreased the predicted probability of biotransformation.

To facilitate interpretation of individual descriptors, SHAP beeswarm plots were generated by plotting SHAP values for every database observation. Positive SHAP values indicate descriptors that increased the predicted probability of biotransformation relative to the average prediction, whereas negative SHAP values indicate descriptors associated with lower predicted probabilities. Numerical descriptors were colored according to their normalized values, while categorical descriptors were colored according to the corresponding category.

**Text S4.2 Subclass-Condition Coverage Analysis.** Subclass-condition coverage plots were generated to summarize empirical biotransformation outcomes, XGBoost predictions, and data coverage across PFAS subclasses and two environmental groupings: solid-to-liquid regime and detailed redox condition. The analysis used the final modeling dataset of 449 observations, consisting of 385 positive and 64 negative biotransformation outcomes after removal of 66 exact duplicate rows from the initial 515 observations. Distinct observations of the same compound under different experimental conditions were retained. Each retained observation contributed once to the solid-regime plot and once to the redox-condition plot. For the solid-regime plot, observations were grouped as aqueous-phase (< 0.01 g mL^-1^), slurry (0.01 ≤ solid-to-liquid ratio < 1.0 g mL^-1^), or moist-solid (≥ 1.0 g mL^-1^). These categories were used only to organize and visualize the coverage analysis. The numerical solid-to-liquid ratio, rather than the categorical solid regime, was used as the model input. For subclass–condition cells containing observations (*n* > 0), the inner pie shows the observed proportions of positive and negative biotransformation outcomes. The area of the inner pie is proportional to the number of retained observations in the cell. The outer ring shows the arithmetic mean of the observation-level out-of-fold XGBoost probabilities of biotransformation:

$${\bar{p}_{g}}^{OOF}= \frac{1}{n_{g}}\sum_{i\in g} \hat{p}_{-k(i)}(X_{i})$$

where *g* denotes a subclass-condition group, *n*_g_ is the number of observations in that group, and *k*(*i*) denotes the outer fold containing observation *i*. Each observation retained its original molecular and environmental inputs and was assigned a probability by the outer-fold model that excluded the corresponding test fold from training. The complementary outer-ring segment represents ${{1-\bar{p}}_{g}}^{OOF}$. Thus, the outer ring represents a mean predicted probability and not the proportion of observations classified as positive at a probability threshold of 0.5.

Original observation identifiers were checked for duplicates in both the curated dataset and the out-of-fold prediction table. Observation-level outcomes, canonical SMILES, and predicted probabilities were joined using a one-to-one mapping. Missing, nonfinite, or out-of-range probabilities were rejected, and the analysis required every retained observation to have exactly one out-of-fold prediction. The observed labels and canonical SMILES in the prediction table were also required to match those in the curated dataset. Because cell-level probabilities represent averages over the observations available within each subclass-condition combination, estimates based on small groups are more sensitive to individual observations and should be interpreted cautiously. In particular, mean out-of-fold probabilities for cells containing fewer than 10 observations were considered descriptive rather than reliable estimates of subclass-condition-specific predictive behavior.

For subclass-condition combinations without observations (*n* = 0), a white center denotes the absence of empirical data, and the outer ring shows an exploratory benchmark scenario prediction. A representative compound was selected for each subclass as the most frequently observed canonical SMILES in the dataset; ties were resolved by lexicographic ordering of the SMILES strings. General molecular descriptors were recalculated from this observed structure. Among records associated with the selected compound, the modal combination of perfluorinated carbon count, charge category, and ionizability was used. The representative profile therefore corresponded to an observed compound rather than a hypothetical molecule constructed by combining median descriptors from multiple compounds.

The fixed environmental settings were selected to provide a common soil/sediment microcosm benchmark while holding non-target environmental variables constant. They were not selected by optimizing the resulting model predictions. For the solid-regime plot, benchmark scenarios used a soil/sediment matrix, a soil/sediment microbiome inoculum, liquid-spiked exposure, and aerobic conditions. Solid-to-liquid ratios of 0.001, 0.1, and 3.0 g mL^-1^ were selected as representative values within the aqueous-phase, slurry, and moist-solid regimes, respectively. For the redox-condition plot, the matrix, inoculum, and exposure mode were held constant, and the solid-to-liquid ratio was fixed at 0.1 g mL^-1^ to represent a common slurry condition. The detailed redox descriptor was varied among aerobic, nitrate-reducing, sulfate-reducing, iron-reducing, methanogenic, and anaerobic-unspecified conditions.

Each benchmark profile was evaluated using the five full-descriptor outer-fold XGBoost pipelines, and the resulting probabilities were averaged with equal weights:

$${\bar{p}_{s}}^{scenario}= \frac{1}{5}\sum_{k=1}^{5} \hat{p}_{k}(X_{s})$$

where *X*_s_ denotes the benchmark input profile and $\hat{p}_{k}$ is the probability generated by outer-fold pipeline *k*. Each pipeline retained the fold-specific preprocessing used during model evaluation, including numerical median imputation, correlation filtering at (|*r*|>0.85), numerical scaling, categorical mode imputation, and one-hot encoding. If stored fold-specific pipeline objects were unavailable, the pipelines were reconstructed using the original outer-fold assignments and previously selected fold-specific hyperparameters; no additional hyperparameter search was performed. Reconstructed pipelines reproduced the stored held-out probabilities with a maximum absolute difference below 10^-5^.

The synthetic benchmark rows were not added to model training. The resulting empty-cell predictions therefore do not constitute out-of-fold validation, unseen-compound prediction, or empirical evidence of transformation under the specified conditions. No inferential statistical comparisons were performed among coverage-plot cells. Observed cells retain their original compound-specific and experimental inputs, whereas empty cells use standardized benchmark inputs; therefore, differences among cells cannot be attributed solely to the environmental condition displayed in the plot. The benchmark predictions were used only to identify untested subclass-condition combinations and generate hypotheses for future experiments.

**Supporting Figures:**

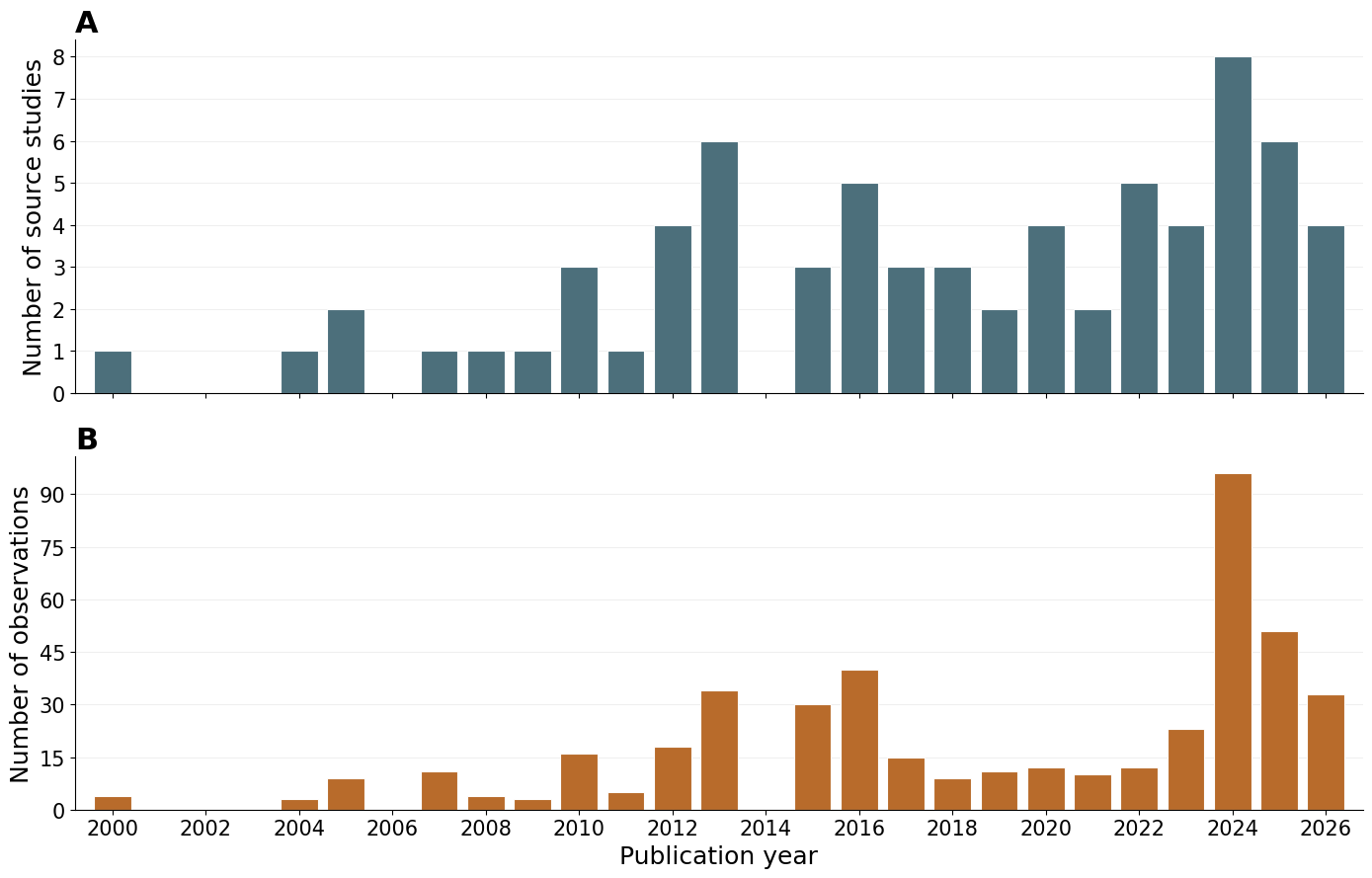

**Figure S1. Temporal distribution of PFAS biotransformation source data.** (A) Number of source studies by publication year and (B) number of extracted observations by publication year. Observation counts represent compound-condition-study observations extracted from each source. Note that panels A and B use different *y*-axis scales.

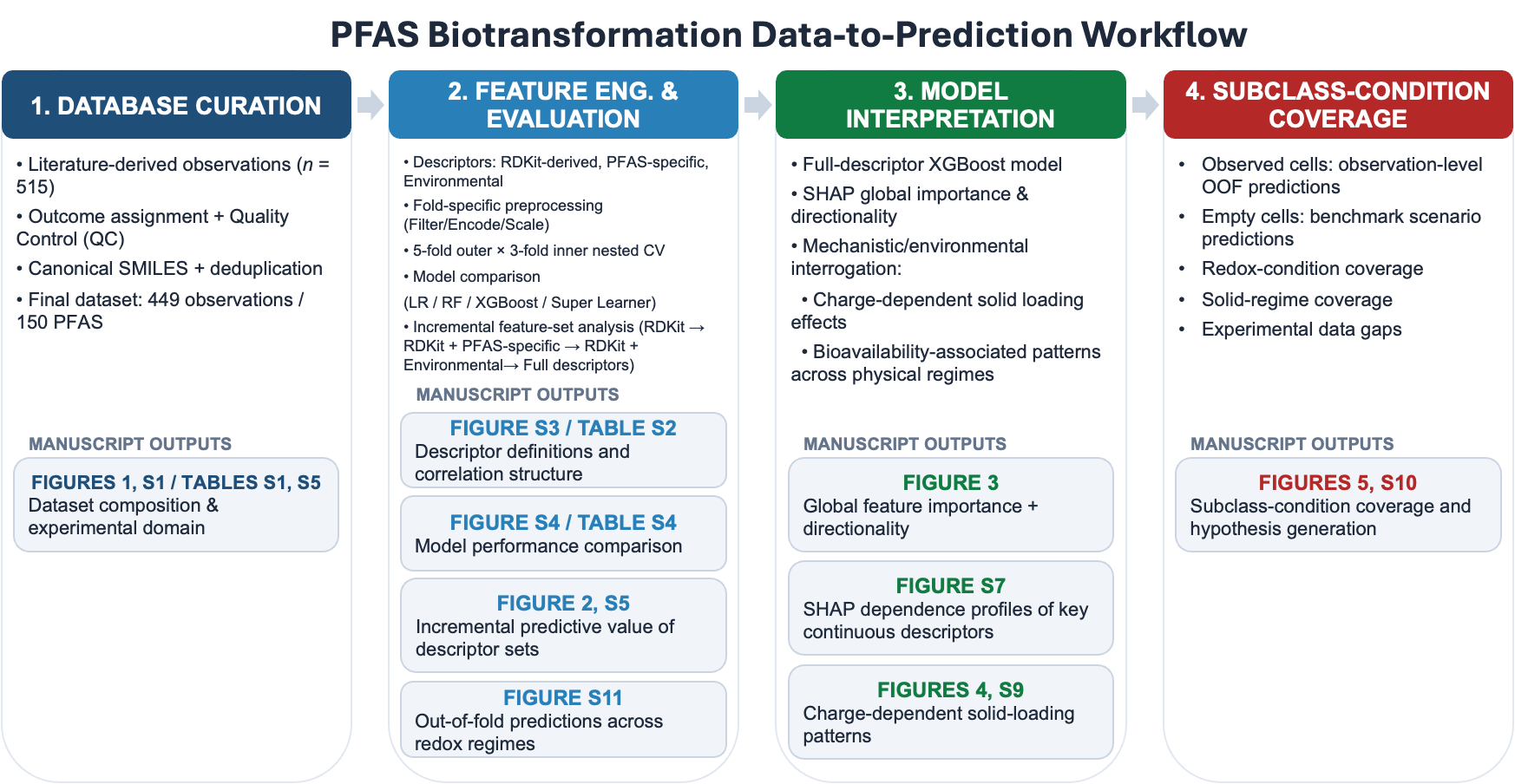

**Figure S2. Overview of the PFAS biotransformation data-to-prediction workflow and corresponding manuscript outputs.** Literature-derived observations were curated and standardized to generate the final modeling dataset of 449 observations representing 150 PFAS compounds. General molecular, PFAS-specific, and environmental descriptors were integrated through fold-specific preprocessing and nested cross-validation to evaluate model architectures and the incremental predictive value of descriptor classes. The selected full-descriptor XGBoost model was subsequently interpreted using SHAP to identify global and condition-dependent influential features of predicted biotransformation. Finally, subclass-condition coverage analyses integrated observed biotransformation outcomes with out-of-fold model predictions across redox conditions and solid-to-liquid regimes. Exploratory benchmark predictions were generated only for unobserved subclass-condition combinations to identify data gaps and generate hypotheses for future experimental testing. Boxes at the bottom of each stage identify the principal figures and supporting analyses generated from each component of the workflow.

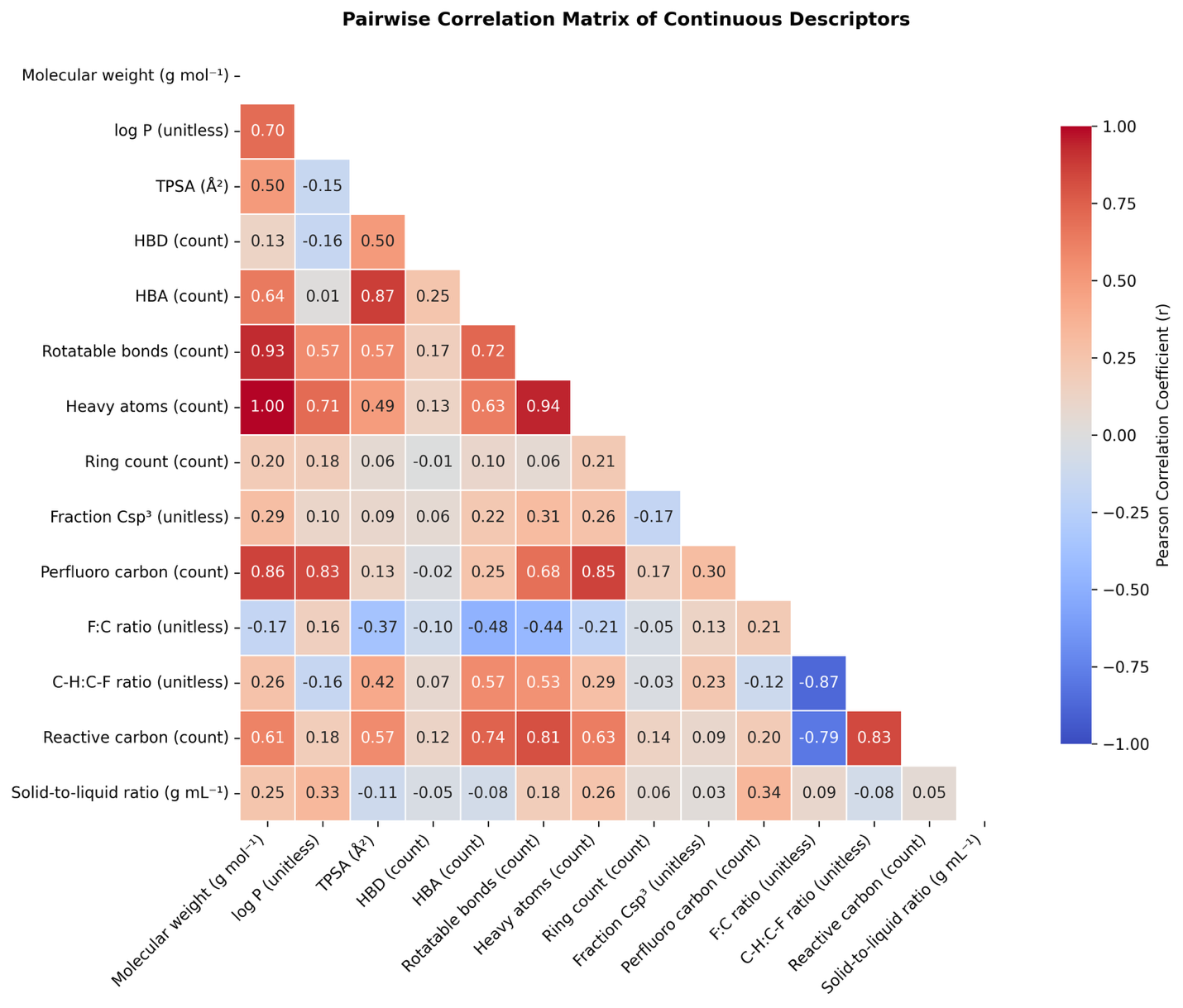

**Figure S3. Pairwise correlation matrix of numerical molecular and environmental descriptors.** The heatmap displays the Pearson correlation coefficients (*r*) among numerical variables used in the machine learning pipeline, ranging from -1.00 (blue) to +1.00 (red). Strong correlations (|*r|* > 0.85) are observed among size-related descriptors (e.g., Molecular weight vs. Heavy atoms, *r* = 1.00; Rotatable bonds vs. Heavy atoms, *r* = 0.94) and structural properties (e.g., F:C ratio vs. C-H:C-F ratio, *r* = -0.87). These strong pairwise linear dependencies justify the inclusion of a correlation filter (|*r|* > 0.85) in the preprocessing workflow to mitigate multicollinearity and feature redundancy.

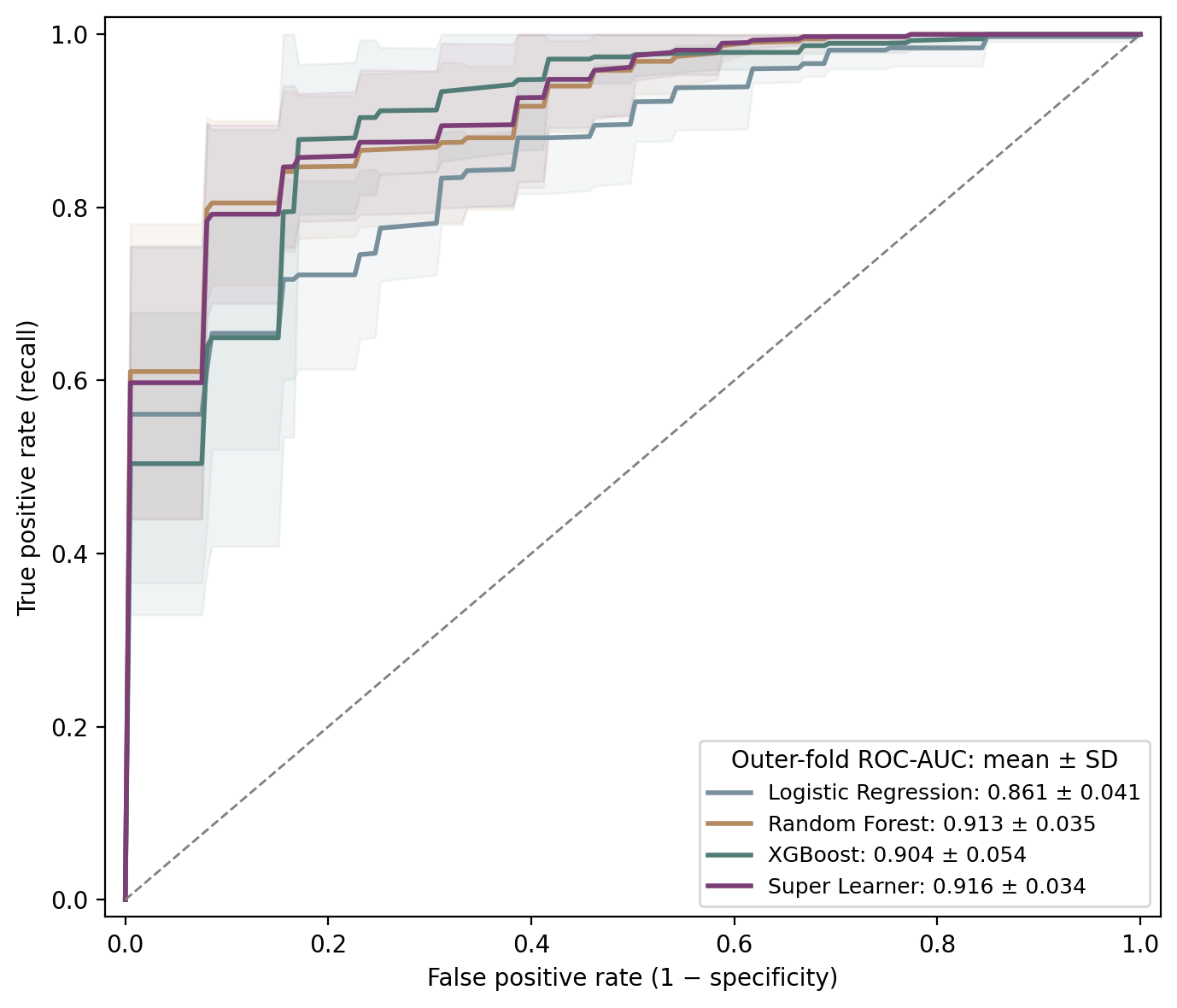

**Figure S4. Receiver operating characteristic (ROC) curves of evaluated machine learning models under nested 5-fold cross-validation.** Solid lines represent the mean ROC curves across the five outer folds for Logistic Regression (AUC = 0.861 ± 0.041), Random Forest (AUC = 0.913 ± 0.035), XGBoost (AUC = 0.904 ± 0.054), and the Super Learner stacked ensemble (AUC = 0.916 ± 0.034). The shaded regions denote ± 1 standard deviation from the mean ROC curve. The gray dashed diagonal line represents the random guess baseline (AUC = 0.500).

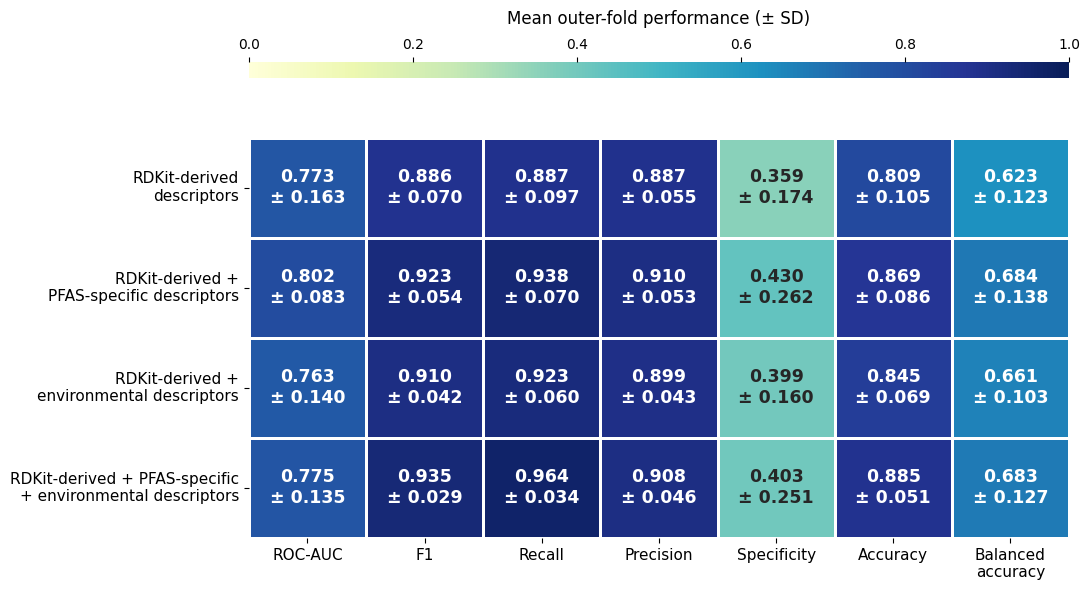

**Figure S5. Comparison of XGBoost performance across descriptor sets using compound-group nested cross-validation.** Models incorporated four feature set configurations: RDKit-derived molecular descriptors alone, RDKit-derived plus PFAS-specific descriptors, RDKit-derived plus environmental descriptors, and full descriptor integration combining all feature spaces. Five-fold outer cross-validation assessed performance on held-out compounds, while three-fold inner cross-validation was used for hyperparameter tuning. Observations sharing the same canonical SMILES were grouped together in both outer and inner splits. Identical splits were used across descriptor sets, with preprocessing fitted within each training partition. Cell values represent the mean **±** standard deviation across the five outer folds; colors indicate mean performance. Threshold-dependent metrics were calculated using a predicted-probability cutoff of 0.5.

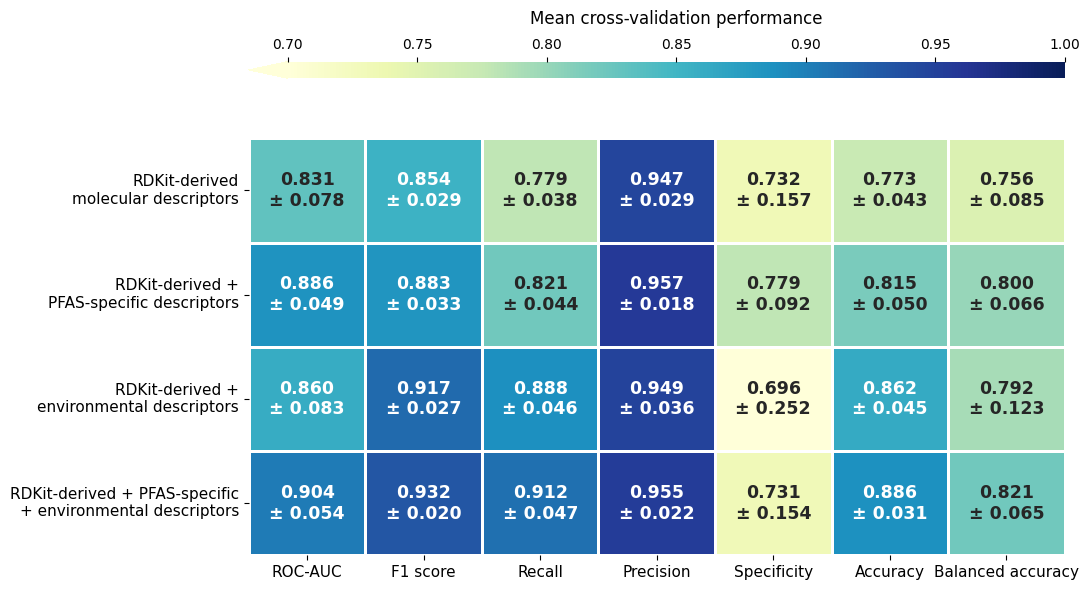

**Figure S6. Incremental impact of domain-specific and environmental descriptors on XGBoost classification performance.** Heatmap displaying out-of-fold classification performance metrics for the XGBoost classifier across four feature set configurations: RDKit-derived molecular descriptors alone, RDKit-derived plus PFAS-specific structural descriptors, RDKit-derived plus environmental descriptors, and full descriptor integration combining all three feature spaces. Predictive performance was evaluated using a stratified 5-fold outer, 3-fold inner nested cross-validation scheme. Cell values represent mean **±** standard deviation across outer cross-validation folds. The top color bar indicates the mean performance scale (0.70-1.00).

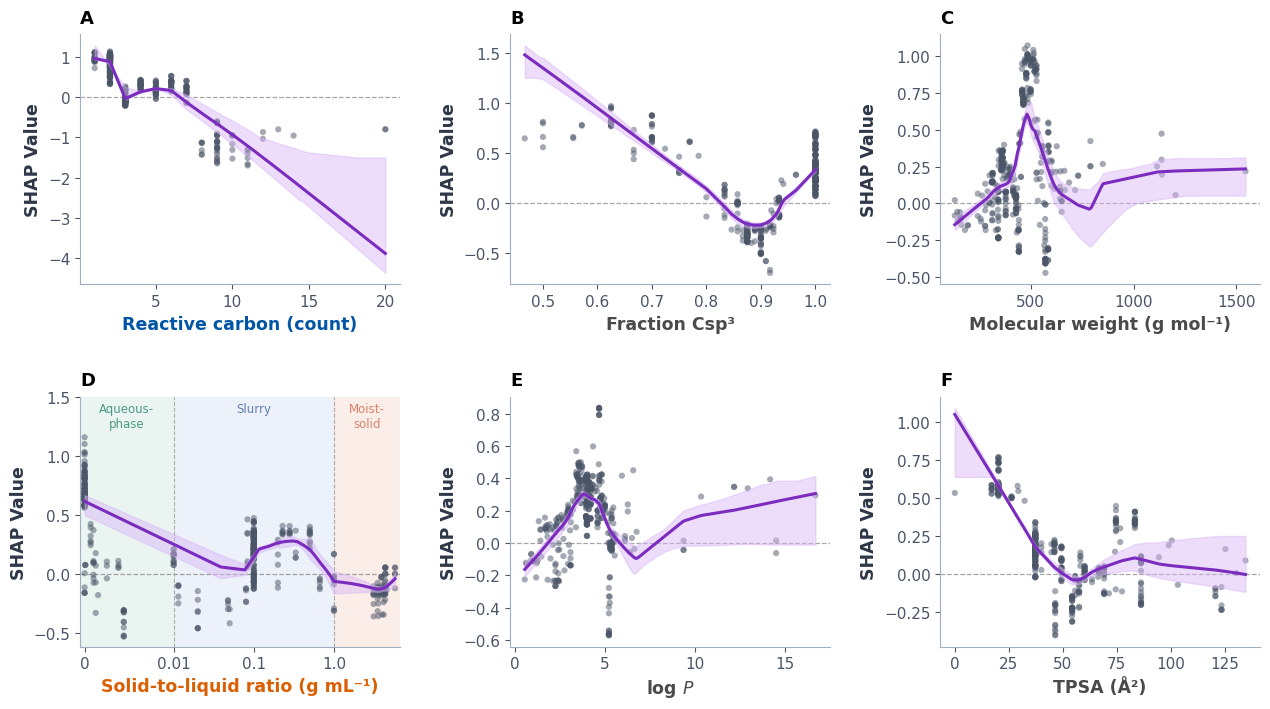

**Figure S7. SHAP dependence profiles illustrating non-linear effects of key molecular, physicochemical, and environmental features on predicted biotransformation probabilities. Panels (A-F) display SHAP dependence relationships across key predictors: (A) reactive carbon count, (B) fraction of Csp^3^ carbons (Fraction Csp^3^), (C) molecular weight, (D) solid-to-liquid ratio (plotted on a symmetrical logarithmic *x*-axis with background shading delineating aqueous-phase, slurry, and moist-solid regimes), (E) octanol-water partition coefficient (log *P*), and (F) topological polar surface area (TPSA). Individual scatter points represent model observations (*n* = 449). Solid curves depict locally weighted scatterplot smoothing (LOWESS) fits with shaded 95% confidence bands. The horizontal dashed line (SHAP value = 0) marks the baseline contribution threshold. *x*-axis label color coding highlights feature categories (blue: PFAS-specific descriptors; orange: environmental/experimental descriptors; black: RDKit-derived descriptors).**

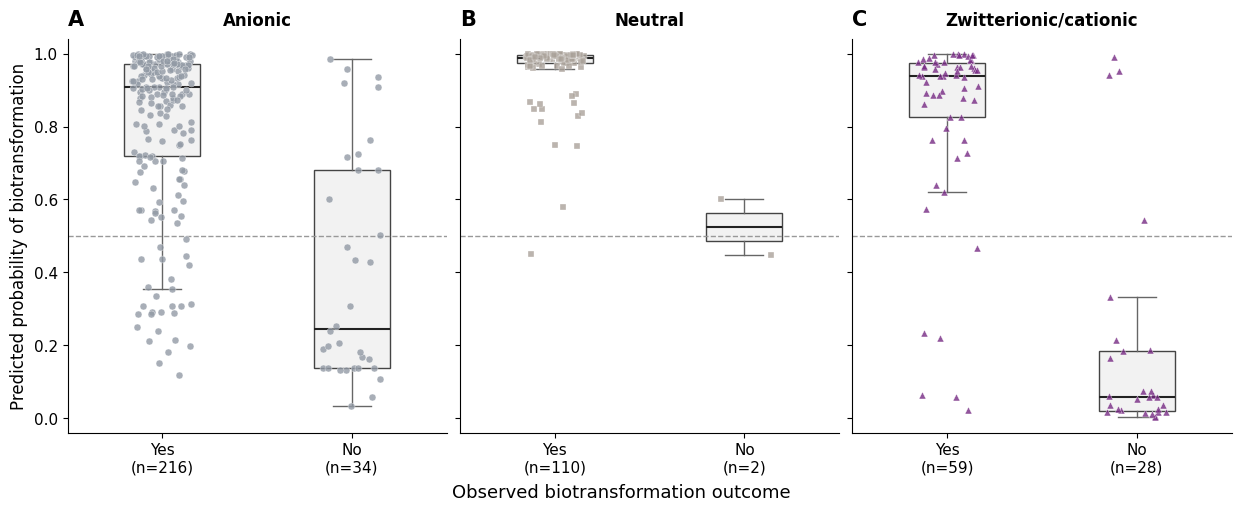

**Figure S8. Out-of-fold XGBoost-predicted biotransformation probabilities versus observed outcomes stratified by charge category.** Comparison of predicted biotransformation probabilities against observed experimental outcomes (Yes vs. No) for (A) anionic (*n* = 250), (B) neutral (*n* = 112), and (C) zwitterionic/cationic (*n* = 87) compounds. The horizontal dashed line denotes the classification decision threshold (*P* = 0.50). Boxplots display the median (solid line) and interquartile range (IQR), while data points represent individual compound-condition-study observations. **Counts below each outcome indicate the number of observations.**

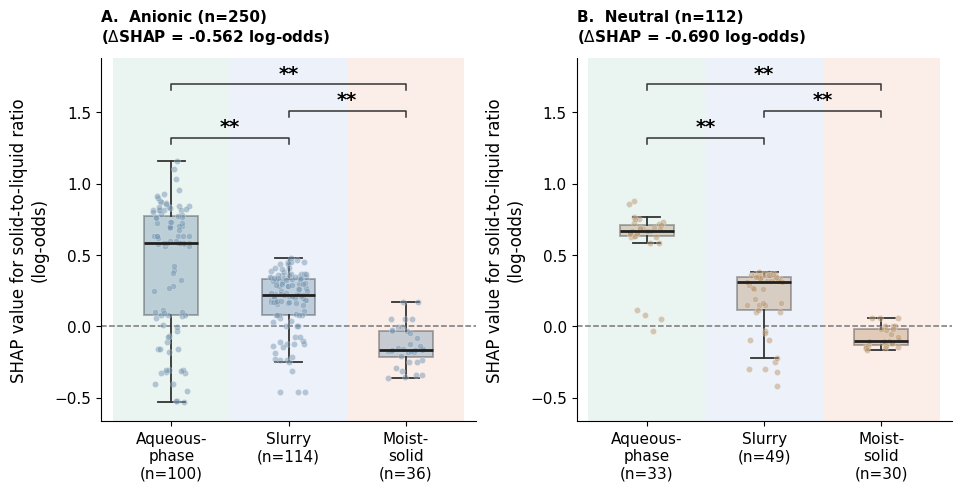

**Figure S9. Solid-to-liquid ratio SHAP contributions across physical regimes for anionic and neutral PFAS.** Group-wise distributions are shown for (A) anionic PFAS (n = 250) and (B) neutral PFAS (n = 112). Observations were grouped into aqueous-phase (x < 0.01 g mL^-1^), slurry (0.01 ≤ x < 1.0 g mL^-1^), and moist-solid conditions (x ≥ 1.0 g mL^-1^). Boxes show the interquartile range and median. Whiskers extend to the most extreme observations within 1.5 interquartile ranges of the box. Blue points in panel A and tan points in panel B represent individual observations. The horizontal dashed line marks zero SHAP contribution. Annotated ΔSHAP values represent the mean contribution under moist-solid conditions minus that under aqueous-phase conditions: −0.562 log-odds for anionic PFAS and −0.690 log-odds for neutral PFAS. Brackets indicate Holm-adjusted pairwise comparisons using two-sided Welch’s t-tests within each charge category (* p < 0.001; ** p < 0.0001); comparisons with adjusted p ≥ 0.001 are not annotated. These tests are exploratory and do not account for within-compound or within-study dependence.

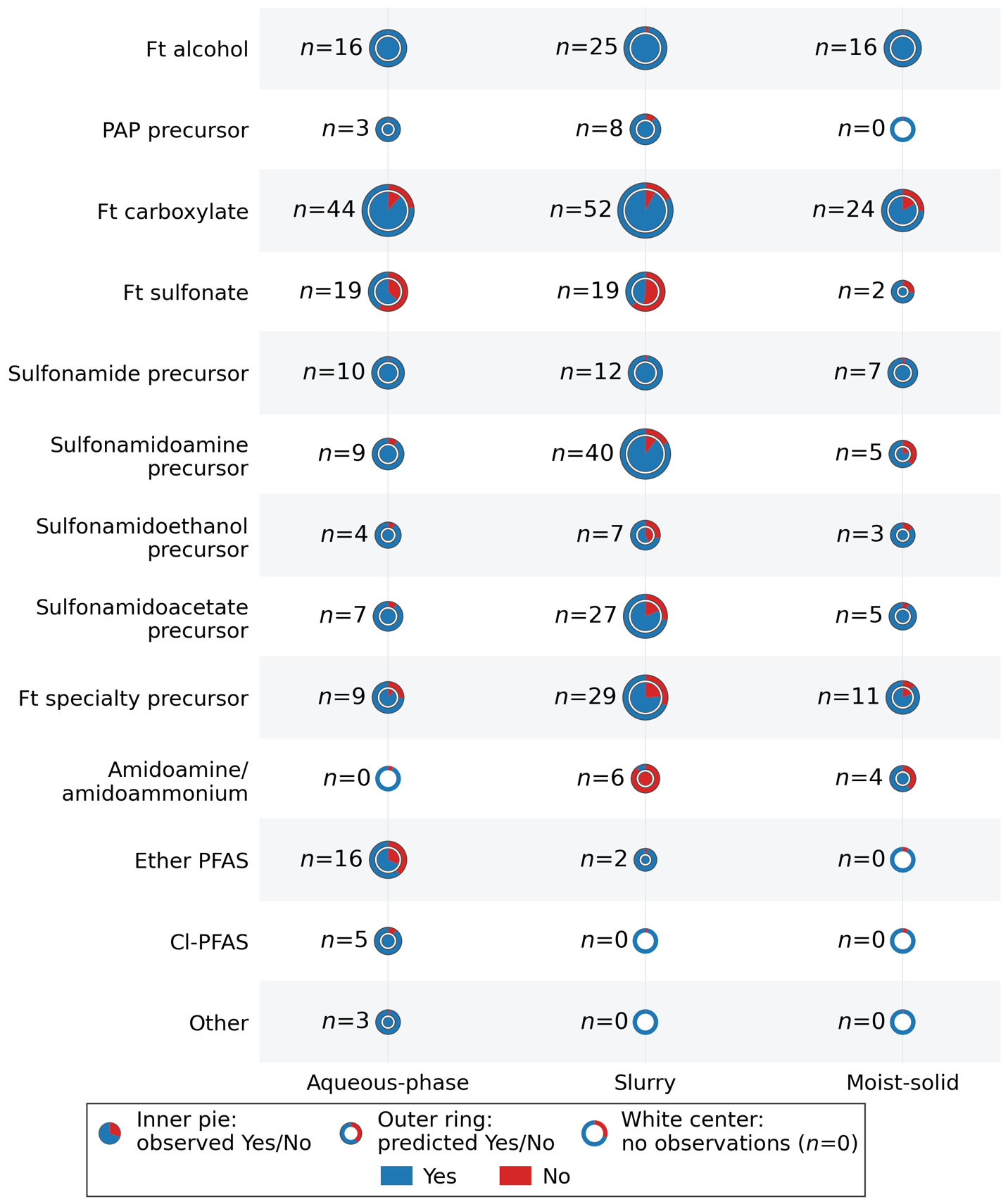

**Figure S10.** **Biotransformation outcomes and predictions by PFAS subclass and solid regime.** For cells containing observations (*n* > 0), inner pies show the observed proportions of positive and negative outcomes, inner-pie area is proportional to *n*, and outer rings show the arithmetic mean observation-level out-of-fold XGBoost probabilities. White centers denote subclass-regime combinations without observations; their outer rings show exploratory benchmark predictions for a representative compound under aqueous-phase, slurry, and moist-solid regimes, respectively.

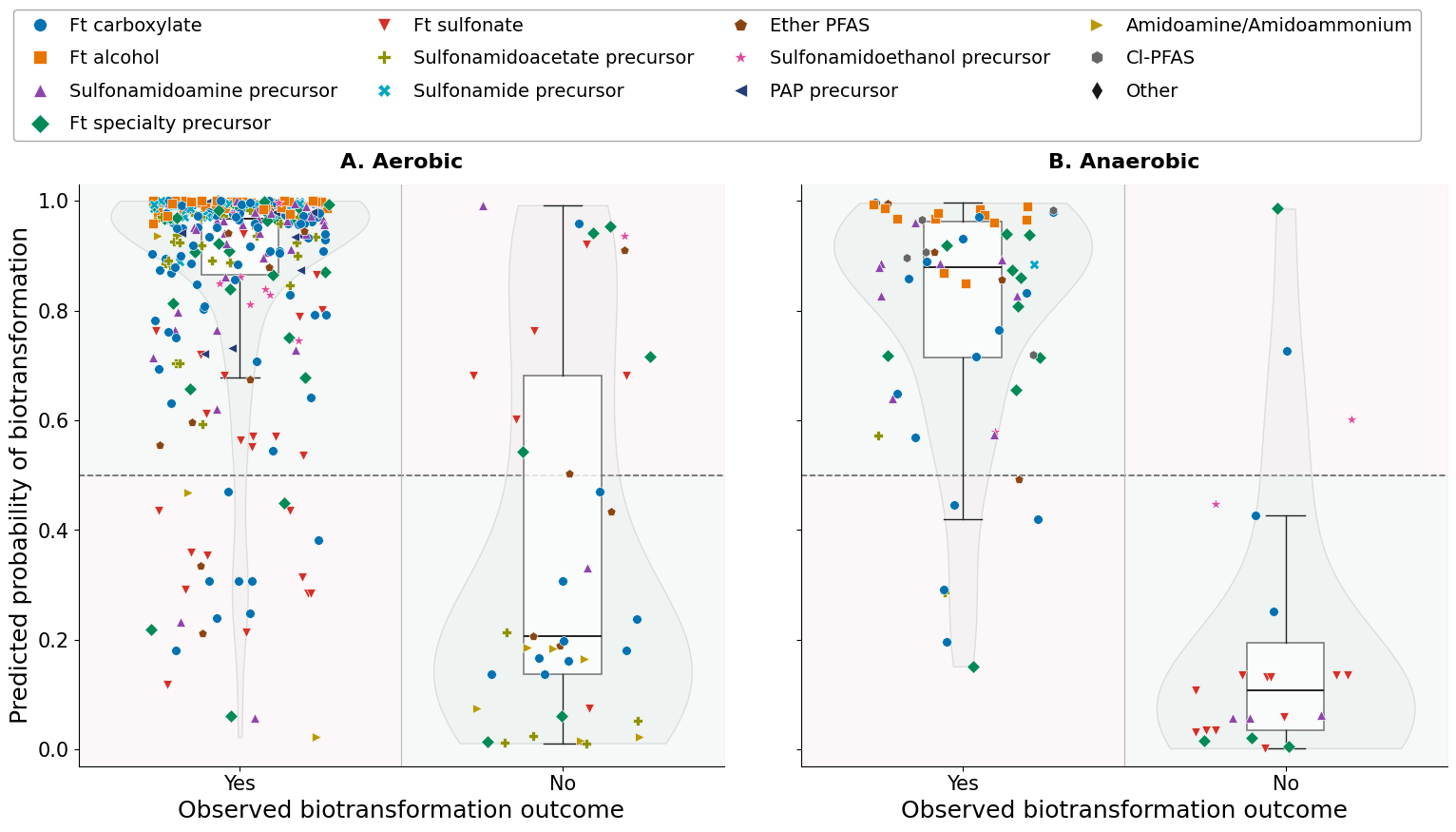

**Figure S11. Observed biotransformation outcomes versus out-of-fold XGBoost-predicted probabilities across redox conditions.** Probabilities were derived from stratified 5-fold outer, 3-fold inner nested cross-validation for (A) aerobic (*n* = 367) and (B) anaerobic (*n* = 82) conditions. Point colors and shapes denote PFAS subclasses; overlaid violin and box plots summarize probability distributions per observed outcome (“Yes” vs. “No”). The horizontal dashed line marks the decision threshold (*y* = 0.5). Green and red background shading indicate correct (true positive/negative) and incorrect (false positive/negative) classifications, respectively. Out-of-fold predictions maintained high recall under both aerobic (0.917) and anaerobic (0.881) conditions, while specificity was higher under anaerobic conditions (0.870 vs. 0.659).

**Supporting Tables:**

**Table S1.** Literature sources and observation counts in the initial PFAS biotransformation compilation before deduplication (515 observations from 70 sources). After preprocessing, 449 observations were retained for modeling. Full observation-level records and extracted experimental descriptors are available at <https://github.com/hyoon-research/PFAS-Biotransformation-ML>.

| **References** | **Observations** | **Unique PFAS** | **PFAS subclasses** | **Matrix types** | **Redox conditions** | **Biotransformation Outcomes** |
| --- | --- | --- | --- | --- | --- | --- |
| Dinglasan et al. (2004)^14^ | 3 | 3 | Ft alcohol; Ft carboxylate | No added solids | Aerobic | Yes: 3 |
| Boulanger et al. (2005)^15^ | 2 | 1 | Sulfonamidoethanol precursor | Activated sludge | Aerobic; Anaerobic unspecified | Yes: 1; No: 1 |
| Wang et al. (2005)^16^ | 7 | 7 | Ft alcohol; Ft carboxylate; Ft specialty precursor | No added solids | Aerobic | Yes: 7 |
| Liu et al. (2007)^17^ | 11 | 6 | Ft alcohol; Ft carboxylate | No added solids; Soil/sediment | Aerobic | Yes: 11 |
| Rhoads et al. (2008)^18^ | 4 | 4 | Sulfonamide precursor; Sulfonamidoacetate precursor; Sulfonamidoethanol precursor | Activated sludge | Aerobic | Yes: 4 |
| Wang et al. (2009)^19^ | 3 | 3 | Ft alcohol; Ft carboxylate | Soil/sediment | Aerobic | Yes: 2; No: 1 |
| Arakaki et al. (2010)^20^ | 1 | 1 | Ft specialty precursor | No added solids | Aerobic | Yes: 1 |
| Lee et al. (2010)^21^ | 5 | 5 | PAP precursor | Activated sludge | Aerobic | Yes: 5 |
| Wang et al. (2011)^22^ | 5 | 5 | Ft alcohol; Ft carboxylate; Ft specialty precursor; Ft sulfonate | Activated sludge | Aerobic | Yes: 5 |
| Dasu et al. (2012)^23^ | 2 | 2 | Ft alcohol; Ft specialty precursor | Soil/sediment | Aerobic | Yes: 2 |
| Wang et al. (2012)^24^ | 8 | 8 | Ft carboxylate | Activated sludge | Aerobic | Yes: 7; No: 1 |
| Benskin et al. (2013)^25^ | 6 | 6 | Sulfonamide precursor; Sulfonamidoacetate precursor; Sulfonamidoethanol precursor | Soil/sediment | Aerobic | Yes: 5; No: 1 |
| Dasu et al. (2013)^26^ | 5 | 5 | Ft alcohol; Ft carboxylate; Ft specialty precursor | Soil/sediment | Aerobic | Yes: 5 |
| Ruan et al. (2013)^27^ | 1 | 1 | Ft specialty precursor | Soil/sediment | Aerobic | Yes: 1 |
| Van Hamme et al. (2013)^28^ | 5 | 5 | Ft carboxylate; Ft sulfonate | No added solids | Aerobic | Yes: 4; No: 1 |
| Zhang et al. (2013)^29^ | 14 | 9 | Ft alcohol; Ft carboxylate | Activated sludge | Methanogenic | Yes: 14 |
| Harding-Marjanovic et al. (2015)^30^ | 6 | 6 | Ft carboxylate; Ft specialty precursor; Ft sulfonate | Soil/sediment | Aerobic | Yes: 6 |
| Meija-Avendaño and Liu (2015)^31^ | 2 | 2 | Sulfonamide precursor; Sulfonamidoethanol precursor | Soil/sediment | Aerobic | Yes: 2 |
| Royer et al. (2015)^32^ | 28 | 8 | Ft alcohol; Ft carboxylate; Ft specialty precursor | Soil/sediment | Aerobic | Yes: 24; No: 4 |
| Dasu and Lee (2016)^33^ | 2 | 2 | Ft carboxylate; Ft specialty precursor | Soil/sediment | Aerobic | Yes: 2 |
| Lewis et al. (2016)^34^ | 20 | 10 | Ft alcohol; Ft carboxylate; Ft specialty precursor; PAP precursor | Activated sludge; No added solids | Aerobic | Yes: 20 |
| Meija-Avendaño et al. (2016)^35^ | 3 | 3 | Amidoamine/Amidoammonium; Sulfonamidoamine precursor | Soil/sediment | Aerobic | Yes: 2; No: 1 |
| Ochoa-Herrera et al. (2016)^36^ | 4 | 1 | Ft sulfonate | Activated sludge | Methanogenic | No: 4 |
| Zhang et al. (2016)^37^ | 12 | 7 | Ft alcohol; Ft carboxylate; Ft specialty precursor; Ft sulfonate | Soil/sediment | Aerobic; Sulfate-reducing | Yes: 11; No: 1 |
| D’Agostino and Mabury (2017)^38^ | 4 | 4 | Ft carboxylate; Ft specialty precursor; Ft sulfonate; Sulfonamidoamine precursor | No added solids | Aerobic | Yes: 3; No: 1 |
| Zhao and Zhu (2017)^39^ | 1 | 1 | Ft alcohol | Soil/sediment | Aerobic | Yes: 1 |
| Lange (2018)^40^ | 5 | 5 | Sulfonamide precursor; Sulfonamidoacetate precursor; Sulfonamidoethanol precursor | Activated sludge | Methanogenic | Yes: 4; No: 1 |
| Li et al. (2018)^41^ | 1 | 1 | Ft alcohol | Activated sludge | Anaerobic unspecified | Yes: 1 |
| Yi et al. (2018)^42^ | 3 | 3 | Ft specialty precursor | Soil/sediment | Sulfate-reducing | Yes: 2; No: 1 |
| Shaw et al. (2019)^43^ | 9 | 9 | Ft alcohol; Ft carboxylate; Ft specialty precursor; Ft sulfonate | No added solids | Aerobic | Yes: 9 |
| Yin et al. (2019)^44^ | 2 | 1 | Ft sulfonate | Soil/sediment | Aerobic; Nitrate-reducing | Yes: 1; No: 1 |
| Zhang et al. (2017)^45^ | 10 | 5 | Sulfonamide precursor; Sulfonamidoacetate precursor; Sulfonamidoethanol precursor | Soil/sediment | Aerobic | Yes: 10 |
| Chen et al. (2020)^46^ | 2 | 2 | Amidoamine/Amidoammonium; Sulfonamidoamine precursor | Soil/sediment | Aerobic | Yes: 2 |
| Hamid et al. (2020)a^47^ | 8 | 8 | Ft alcohol; Ft carboxylate; Ft sulfonate | Soil/sediment | Aerobic | Yes: 8 |
| Hamid et al. (2020)b^48^ | 3 | 1 | Ft sulfonate | Soil/sediment | Aerobic | Yes: 3 |
| Hamid et al. (2020)c^49^ | 2 | 1 | Ft sulfonate | Soil/sediment | Aerobic | Yes: 2 |
| Joudan and Mabury (2022)^50^ | 3 | 3 | Ether PFAS; Ft specialty precursor | Activated sludge | Aerobic | Yes: 3 |
| Liu et al. (2021)^51^ | 7 | 7 | Amidoamine/Amidoammonium; Sulfonamide precursor; Sulfonamidoacetate precursor; Sulfonamidoamine precursor | Soil/sediment | Aerobic | Yes: 7 |
| Cook et al. (2022)^52^ | 3 | 3 | Sulfonamide precursor; Sulfonamidoacetate precursor; Sulfonamidoamine precursor | No added solids | Aerobic | Yes: 3 |
| Mendez et al. (2022)^53^ | 2 | 2 | Ft carboxylate; Ft sulfonate | No added solids | Aerobic | Yes: 2 |
| Olivares et al. (2022)^54^ | 2 | 2 | Ft specialty precursor; Ft sulfonate | Soil/sediment | Aerobic | Yes: 2 |
| Yan et al. (2022)^55^ | 3 | 1 | Ft alcohol | Soil/sediment | Iron-reducing; Nitrate-reducing; Sulfate-reducing | Yes: 3 |
| Yi et al. (2022)^56^ | 2 | 2 | Ft specialty precursor | Soil/sediment | Nitrate-reducing | Yes: 2 |
| Dong et al. (2023)^57^ | 5 | 5 | Ft alcohol; Ft carboxylate | Soil/sediment | Aerobic | Yes: 5 |
| Jin et al. (2023)^58^ | 12 | 12 | Ether PFAS | Activated sludge | Aerobic | Yes: 7; No: 5 |
| Liu et al. (2023)^59^ | 2 | 2 | Ft specialty precursor | Soil/sediment | Aerobic | No: 2 |
| Ruyle et al. (2023)^60^ | 4 | 3 | Sulfonamide precursor; Sulfonamidoacetate precursor; Sulfonamidoamine precursor | Soil/sediment | Aerobic | Yes: 4 |
| Dong et al. (2024)^61^ | 52 | 50 | Amidoamine/Amidoammonium; Sulfonamide precursor; Sulfonamidoacetate precursor; Sulfonamidoamine precursor | Soil/sediment | Aerobic | Yes: 42; No: 10 |
| Fang et al. (2024)^62^ | 3 | 3 | Ft specialty precursor; Ft sulfonate; Sulfonamidoamine precursor | Activated sludge | Aerobic | Yes: 2; No: 1 |
| Geng and Helbling (2024)^63^ | 8 | 8 | Ft carboxylate; Ft sulfonate | Activated sludge | Aerobic | Yes: 8 |
| Grimberg et al. (2024)^64^ | 2 | 1 | Ft sulfonate | No added solids | Aerobic | Yes: 1; No: 1 |
| Kim et al. (2024)^65^ | 33 | 5 | Ft alcohol; Ft specialty precursor; Ft sulfonate | No added solids | Aerobic | Yes: 27; No: 6 |
| LaFond et al. (2024)^66^ | 19 | 16 | Ft sulfonate; Sulfonamidoamine precursor; Sulfonamidoacetate precursor; Sulfonamide precursor; Sulfonamidoethanol precursor; Ft carboxylate; Ft specialty precursor; Other | No added solids | Aerobic | Yes: 16; No: 3 |
| Wu et al. (2024)^67^ | 3 | 3 | Ft carboxylate | Activated sludge | Aerobic | Yes: 3 |
| Yan et al. (2024)^68^ | 6 | 6 | Ft alcohol; Ft carboxylate; Ft sulfonate | Soil/sediment | Aerobic | Yes: 6 |
| Fang et al. (2025)a^69^ | 8 | 8 | Ft specialty precursor; Ft sulfonate; Sulfonamidoamine precursor | Soil/sediment | Aerobic | Yes: 5; No: 3 |
| Fang et al. (2025)b^70^ | 27 | 9 | Ft specialty precursor; Ft sulfonate; Sulfonamidoamine precursor | Soil/sediment | Iron-reducing; Nitrate-reducing; Sulfate-reducing | Yes: 15; No: 12 |
| Geng and Helbling (2026)^71^ | 13 | 11 | Other; Sulfonamide precursor; Sulfonamidoacetate precursor; Sulfonamidoamine precursor; Sulfonamidoethanol precursor | No added solids | Aerobic | Yes: 13 |
| Kabir et al. (2025)^72^ | 7 | 6 | Ft alcohol; Ft carboxylate; Ft sulfonate | No added solids | Aerobic | Yes: 7 |
| Wang et al. (2025)^73^ | 5 | 5 | Ft alcohol; Ft carboxylate | Soil/sediment | Anaerobic unspecified | Yes: 4; No: 1 |
| Yan et al. (2025)^74^ | 1 | 1 | Sulfonamide precursor | Soil/sediment | Aerobic | Yes: 1 |
| Yaqoob et al. (2025)^75^ | 3 | 1 | Ft carboxylate | Activated sludge | Anaerobic unspecified; Methanogenic; Nitrate-reducing | Yes: 1; No: 2 |
| Jin et al. (2026)^76^ | 9 | 6 | Cl-PFAS; Ether PFAS | Activated sludge; No added solids | Anaerobic unspecified | Yes: 9 |
| Wang et al. (2026)^77^ | 19 | 2 | Ft carboxylate | No added solids | Aerobic | Yes: 6; No: 13 |
| Lange (2000)^78^ | 4 | 4 | Sulfonamidoethanol precursor; Sulfonamidoacetate precursor; Sulfonamide precursor; | Activated sludge | Aerobic | Yes: 4 |
| Liu et al. (2010)^79^ | 10 | 6 | Ft alcohol; Ft carboxylate; Ft specialty precursor; | No added solids; Soil/sediment | Aerobic | Yes: 10 |
| Zhao et al. (2012)^80^ | 6 | 6 | Ft alcohol; Ft carboxylate; Ft specialty precursor; | Soil/sediment | Aerobic | Yes: 6 |
| Kim et al. (2012)^81^ | 4 | 2 | Ft alcohol | No added solids | Aerobic | Yes: 4 |
| Kim et al. (2013)^82^ | 13 | 2 | Ft alcohol; Ft carboxylate | No added solids | Aerobic | Yes: 10; No: 3 |
| Lafond et al., (2026)^83^ | 6 | 6 | Ft sulfonate; Sulfonamide precursor; Ft specialty precursor; Amidoamine/Amidoammonium | Soil/sediment | Aerobic | Yes: 3; No: 3 |

**Table S2.** Descriptor sets used for machine-learning prediction of PFAS biotransformation outcomes.

| **Descriptor set** | **Descriptor** | **Data type** | **Unit or categories** | **Source or derivation** |
| --- | --- | --- | --- | --- |
| RDKit-derived molecular descriptors | Molecular weight | Numeric | g mol^-1^ | Calculated from SMILES using RDKit |
|  | Octanol-water partition coefficient (log *P*) | Numeric | Unitless | Calculated from SMILES using RDKit |
|  | Topological polar surface area (TPSA) | Numeric | Å^2^ | Calculated from SMILES using RDKit |
|  | Hydrogen bond donors | Numeric | Count | Calculated from SMILES using RDKit |
|  | Hydrogen bond acceptors | Numeric | Count | Calculated from SMILES using RDKit |
|  | Rotatable bonds | Numeric | Count | Calculated from SMILES using RDKit |
|  | Heavy atom count | Numeric | Count | Calculated from SMILES using RDKit |
|  | Ring count | Numeric | Count | Calculated from SMILES using RDKit |
|  | Fraction of sp^3^-hybridized carbons | Numeric | Unitless | Calculated from SMILES using RDKit |
| PFAS-specific descriptors | Perfluorinated carbon number | Numeric | Count | Curated from PFAS structure |
|  | Fluorine-to-carbon ratio | Numeric | Unitless | Calculated from SMILES using RDKit atom counts |
|  | Carbon-hydrogen to carbon-fluorine bond ratio | Numeric | Unitless | Calculated from SMILES using RDKit bond and hydrogen counts |
|  | Reactive carbon count | Numeric | Count | Calculated from SMILES as carbon atoms with at least one C-H bond or bonded to a heteroatom other than fluorine |
|  | PFAS subclass | Categorical | Ft carboxylate, Ft sulfonate, Ft alcohol, PAP precursor, sulfonamide precursor, sulfonamidoamine precursor, sulfonamidoethanol precursor, sulfonamidoacetate precursor, Ft specialty precursor,^a^ ether PFAS, amidoamine/amidoammonium, Cl-PFAS, other | Assigned from PFAS structure and reported compound identity |
|  | Charge category | Categorical | Anionic, neutral, zwitterionic/cationic | Curated from compound structure and reported or expected ionization state |
|  | Ionizability | Categorical | Yes, No | Curated from compound functional groups |
| Environmental descriptors | Solid-to-liquid ratio | Numeric | g mL^-1^ | Extracted or calculated from experimental conditions |
|  | Matrix type | Categorical | Soil/sediment, activated sludge, no added solids | Curated from experimental matrix reported in source studies |
|  | Inoculum type | Categorical | Soil/sediment microbiome, activated sludge microbiome, pure culture, mixed culture | Curated from inoculum type reported in source studies |
|  | Redox condition | Categorical | Aerobic, nitrate-reducing, sulfate-reducing, iron-reducing, methanogenic, anaerobic unspecified | Curated from reported experimental redox condition |
|  | PFAS spiking phase | Categorical | Liquid-spiked, presorbed | Curated from reported experimental setup |

^a^Fluorotelomer-derived compounds that did not belong to the major fluorotelomer subclasses (e.g., alcohols, sulfonates, carboxylates, or sulfonamides) were grouped as 'Ft specialty precursors' to avoid creating sparsely populated subclasses.

**Table S3.** Hyperparameter search spaces used for model optimization within nested cross-validation.

| **Model** | **Hyperparameter** | **Candidate values** |
| --- | --- | --- |
| Logistic Regression | Inverse regularization strength, *C* | 20 logarithmically spaced values from 10^-3^ to 10^2^ |
|  | L1 mixing ratio | 0.0, 0.1, 0.3, 0.5, 0.7, 0.9, 1.0 |
| Random Forest | Number of trees | 100, 200, 300, 500 |
|  | Maximum tree depth | None, 5, 10, 15 |
|  | Minimum samples required to split | 2, 5, 10 |
|  | Minimum samples per leaf | 1, 2, 4 |
|  | Features considered per split | sqrt, log2 |
| XGBoost | Number of boosting rounds | 100, 200, 300, 500 |
|  | Maximum tree depth | 3, 5, 7, 10 |
|  | Learning rate | 0.01, 0.03, 0.10, 0.20 |
|  | Row subsampling fraction | 0.6, 0.8, 1.0 |
|  | Column subsampling fraction per tree | 0.6, 0.8, 1.0 |
| Super Learner (Stacked Ensemble) | Meta-learner architecture | Convex weighted ensemble of base-model probabilities |
|  | Weight constraints | *w*_i_ ≥ 0, Σ *w*_i_ = 1 |
|  | Optimization objective | Unweighted binary log-loss minimization (SLSQP) |
|  | Meta-training input | Out-of-fold predicted probabilities from base models |

Notes: Hyperparameters were optimized using randomized search with 15 candidate combinations per outer training partition and mean three-fold inner-validation ROC-AUC as the selection criterion. For Random Forest, “None” indicates unrestricted maximum tree depth. For the Super Learner, out-of-fold base-model probabilities were generated within each outer training partition. For each meta-fold, base learners were tuned exclusively within the meta-training partition using randomized search with 15 candidate configurations and three-fold cross-validation, with mean ROC-AUC as the selection criterion, and then used to predict the held-out meta-validation partition. Non-negative ensemble weights constrained to sum to 1 were fitted to the resulting out-of-fold probabilities by minimizing unweighted binary log-loss using SLSQP. These weights were applied to the corresponding base-model outer-test probabilities saved from the original nested-cross-validation pipeline. Selected base-model configurations could differ across outer folds and meta-folds.

**Table S4. Performance comparison of machine-learning models for observation-level PFAS biotransformation prediction.** Logistic regression, Random Forest, XGBoost, and a Super Learner stacked ensemble were evaluated using the full descriptor set, including RDKit-derived molecular descriptors, curated PFAS chemical descriptors, and environmental descriptors. Performance was assessed by stratified 5-fold outer, 3-fold inner nested cross-validation at the observation level. Values represent mean ± standard deviation across folds. Three uninformative reference baselines are included for comparison.

|  | **Model /**  **Baseline Strategy** | **ROC-AUC** | **F1 score** | **Recall** | **Precision** | **Specificity** | **Accuracy** | **Balanced accuracy** |
| --- | --- | --- | --- | --- | --- | --- | --- | --- |
| Supervised ML Models (Full Descriptors) | Logistic Regression | 0.861 ± 0.041 | 0.858 ± 0.019 | 0.787 ± 0.041 | 0.945 ± 0.022 | 0.718 ± 0.119 | 0.777 ± 0.027 | 0.752 ± 0.049 |
|  | Random Forest | 0.913 ± 0.035 | 0.935 ± 0.021 | 0.943 ± 0.033 | 0.928 ± 0.015 | 0.560 ± 0.103 | 0.889 ± 0.035 | 0.752 ± 0.059 |
|  | XGBoost | 0.904 ± 0.054 | 0.932 ± 0.020 | 0.912 ± 0.047 | 0.955 ± 0.022 | 0.731 ± 0.154 | 0.886 ± 0.031 | 0.821 ± 0.065 |
|  | Super Learner | 0.916 ± 0.034 | 0.938 ± 0.018 | 0.943 ± 0.033 | 0.933 ± 0.015 | 0.591 ± 0.116 | 0.893 ± 0.029 | 0.767 ± 0.058 |
| Reference Baselines | Majority Class (Always Positive) | 0.500 | 0.923 | 1.000 | 0.857 | 0.000 | 0.857 | 0.500 |
|  | Stratified Random Guess (*p* = 0.857) | 0.500 | 0.857 | 0.857 | 0.857 | 0.143 | 0.756 | 0.500 |
|  | Uniform Random Guess (*p* = 0.500) | 0.500 | 0.632 | 0.500 | 0.857 | 0.500 | 0.500 | 0.500 |

**Table S5. Distribution of key categorical descriptors before and after preprocessing of the literature-derived PFAS biotransformation database.** Counts and percentages are shown for the initially compiled dataset (n = 515) and the final modeling dataset after canonical SMILES standardization and removal of exact duplicate observations (n = 449). Variables summarized include ionizability, inoculum type, detailed redox condition, solid-phase category, PFAS spiking phase, and PFAS origin.

| **Descriptors** | **Category** | **Before preprocessing**  **(*n* = 515)** | **After preprocessing**  **(*n* = 449)** |
| --- | --- | --- | --- |
| Ionizable | Yes | 406 (78.8%) | 370 (82.4%) |
|  | No | 109 (21.2%) | 79 (17.6%) |
| Inoculum Type | Soil/sediment microbiome | 292 (56.7%) | 255 (56.8%) |
|  | Activated sludge microbiome | 129 (25.0%) | 128 (28.5%) |
|  | Pure culture | 86 (16.7%) | 63 (14.0%) |
|  | Mixed Culture | 8 (1.6%) | 3 (0.7%) |
| Redox Condition | Aerobic | 432 (83.9%) | 367 (81.7%) |
|  | Methanogenic | 24 (4.7%) | 23 (5.1%) |
|  | Sulfate-reducing | 18 (3.5%) | 18 (4.0%) |
|  | Anaerobic unspecified | 17 (3.3%) | 17 (3.8%) |
|  | Nitrate-reducing | 14 (2.7%) | 14 (3.1%) |
|  | Iron-reducing | 10 (1.9%) | 10 (2.2%) |
| Solid Category | Slurry | 228 (44.3%) | 227 (50.6%) |
|  | Aqueous-phase | 202 (39.2%) | 145 (32.3%) |
|  | Moist-solid | 85 (16.5%) | 77 (17.1%) |
| PFAS Spiking Phase | Liquid-spiked | 477 (92.6%) | 417 (92.9%) |
|  | Pre-sorbed | 38 (7.4%) | 32 (7.1%) |
| PFAS Origin | Parent | 325 (63.1%) | 261 (58.1%) |
|  | Intermediate | 190 (36.9%) | 188 (41.9%) |

**Table S6. Subclass-level prediction agreement for the final XGBoost model.** Prediction agreement was calculated from out-of-fold predictions generated during 5-fold outer, 3-fold inner stratified nested cross-validation. Each observation represents a compound-condition-study observation.

| **PFAS Subclass** | **Observations** | **Observed Yes** | **Recall^a^** | **Accuracy^b^ (95% CI^c^)** | **Balanced accuracy^d^** |
| --- | --- | --- | --- | --- | --- |
| Ft alcohol | 57 | 57 (100.0%) | 1.000 | 1.000 (0.937-1.000) | N/A |
| Sulfonamide precursor | 29 | 29 (100.0%) | 1.000 | 1.000 (0.883-1.000) | N/A |
| PAP precursor | 11 | 11 (100.0%) | 1.000 | 1.000 (0.741-1.000) | N/A |
| Cl-PFAS | 5 | 5 (100.0%) | 1.000 | 1.000 (0.566-1.000) | N/A |
| Other | 3 | 3 (100.0%) | 1.000 | 1.000 (0.439-1.000) | N/A |
| Sulfonamidoacetate precursor | 39 | 34 (87.2%) | 0.971 | 0.974 (0.868-0.995) | 0.985 |
| Sulfonamidoamine precursor | 54 | 49 (90.7%) | 0.959 | 0.944 (0.849-0.981) | 0.880 |
| Ft carboxylate | 120 | 107 (89.2%) | 0.888 | 0.883 (0.814-0.929) | 0.867 |
| Sulfonamidoethanol precursor | 14 | 11 (78.6%) | 1.000 | 0.857 (0.601-0.960) | 0.667 |
| Ft specialty precursor | 49 | 39 (79.6%) | 0.897 | 0.816 (0.686-0.900) | 0.699 |
| Amidoamine/Amidoammonium | 10 | 4 (40.0%) | 0.500 | 0.800 (0.490-0.943) | 0.750 |
| Ether PFAS | 18 | 13 (72.2%) | 0.769 | 0.722 (0.491-0.875) | 0.685 |
| Ft sulfonate | 40 | 23 (57.5%) | 0.565 | 0.625 (0.470-0.758) | 0.636 |

^a^Recall indicates the fraction of observed biotransformed observations correctly predicted as biotransformed.

^b^Accuracy indicates the fraction of observations for which the predicted binary class matched the observed biotransformation outcome using a 0.5 probability threshold.

^c^Confidence intervals (CI) were calculated using the Wilson binomial method.

^d^Balanced accuracy is reported for subclasses containing both observed positive and negative outcomes; N/A values indicate subclasses for which balanced accuracy could not be calculated due to the absence of negative outcomes.

**Table S7.** Acronyms and abbreviations used throughout the manuscript and Supporting Information.

| **Acronym** | **Definition** |
| --- | --- |
| AFFF | Aqueous film-forming foam |
| C-H:C-F | Carbon-hydrogen to carbon-fluorine bond ratio |
| Csp^3^ | Fraction of sp^3^-hybridized carbons |
| DOC | Dissolved organic carbon |
| F:C | Fluorine-to-carbon ratio |
| FTAB | Fluorotelomer sulfonamide alkylbetaine |
| FTCA | Fluorotelomer carboxylate |
| FTOH (FtOH) | Fluorotelomer alcohol |
| FTS (FtS) | Fluorotelomer sulfonate |
| Ft alcohol | Fluorotelomer alcohol subclass |
| Ft carboxylate | Fluorotelomer carboxylate subclass |
| Ft specialty precursor | Fluorotelomer specialty precursor subclass |
| Ft sulfonate | Fluorotelomer sulfonate subclass |
| *K*_d_ | Distribution coefficient |
| *K*_OC_ | Organic carbon-normalized distribution coefficient |
| log *P* | Octanol-water partition coefficient |
| LOWESS | Locally weighted scatterplot smoothing |
| ML | Machine learning |
| PAP | Polyfluoroalkyl phosphate ester |
| PAP precursor | Polyfluoroalkyl phosphate ester precursor subclass |
| PFAS | Per- and polyfluoroalkyl substances |
| PFCA | Perfluoroalkyl carboxylic acid |
| PFOS | Perfluorooctane sulfonate |
| QSAR | Quantitative structure–activity relationship |
| QSPR | Quantitative structure–property relationship |
| RDKit | Open-source cheminformatics toolkit |
| ROC-AUC | Area under the receiver operating characteristic curve |
| SHAP | SHapley Additive exPlanations |
| SMILES | Simplified Molecular Input Line Entry System |
| TPSA | Topological polar surface area |
| XGBoost | Extreme Gradient Boosting |
